# Nonparental Shared Care and Attachment in the Standard Cross-Cultural Sample

**DOI:** 10.64898/2026.12.03.771254

**Authors:** Hanson Park, Jungwon Choi, Jihun Kwon

## Abstract

**Objective:** To determine which aspects of caregiving relevant to attachment in shared care can be compared across societies and which require observations of individual children and caregivers.

**Methods:** We evaluated 30 exploratory hypotheses using society-level ratings from the Standard Cross-Cultural Sample (186 societies). Analyses used hypothesis-specific complete cases, macroarea-adjusted regressions, and within-society comparisons of developmental stages. We applied the Benjamini–Hochberg correction across all 30 hypotheses.

**Results:** Twenty-eight hypotheses could be estimated in samples of 43–139 societies. Only the descriptive comparison of paternal proximity met the adjusted threshold. On a five-point scale, proximity was higher in early childhood than in infancy in 50 societies, unchanged in 85, and lower in 4 (mean paired difference 0.367 points, 95% confidence interval 0.263–0.471, adjusted p < 0.001). Six other tests met only the nominal threshold, five in the predicted direction. Sparse categories precluded estimation for prolonged crying and sex differences in punishment and affection.

**Conclusion:** Historical ratings placed fathers closer to children in early childhood than in infancy. Determining whether a child repeatedly seeks comfort from the same caregiver requires observation of individual relationships. Priorities for follow-up include public expressions of affection and responses to distress, older children’s roles around weaning, and continuity of comfort across caregiver changes.

## Introduction

An infant may spend much of the day with one caregiver and seek someone else when frightened. In attachment theory, a caregiver can provide a safe haven during distress and a secure base for exploration once distress subsides. Studies of children placed in foster care and of children assessed separately with their mothers and fathers characterize attachment within a particular relationship.^1,2^ The Strange Situation Procedure likewise assesses how a child responds to a particular caregiver on reunion after separation.^3^ Where several people share daily care, identifying the person who is present answers only part of the clinical question.

Caregiving practices also influence what an observer can infer from a child’s behavior. Ethnographic studies describe different ways of responding sensitively to an infant’s signals.^4^ In a Korean study using the Strange Situation Procedure, mothers approached their infants on reunion more often, and infants approached their mothers less often, than in the Baltimore comparison sample.^5^ The opportunity for an infant to initiate contact therefore depended in part on what the mother did first. The developmental niche framework places such encounters in the context of the child’s physical and social settings, local customs of care, and the psychology of caregivers.^6^ Here, shared care refers to arrangements in which several people routinely care for a child. Among the Mbendjele BaYaka of the Republic of the Congo, an average of 14.4 caregivers other than the mother spent time near a child, 7.2 had physical contact with the child, and 2.5 responded to crying. These networks included both kin and nonkin.^7^ A similar distinction matters in foster care, where clinicians may need to establish who provides routine care, whom the child seeks when distressed, and who repeatedly responds.

Two traditions of cross-cultural research provide complementary evidence about care (Table 1). One preserves descriptions of what happened in particular settings. Yale University’s Cross-Cultural Survey, begun in 1935, developed a common indexing system for ethnographic accounts. Its successor, the Human Relations Area Files (HRAF), was established in 1949 as an interuniversity consortium. Its ethnographic collection classifies societies using the Outline of World Cultures and indexes passages by subject using the Outline of Cultural Materials. The collection became available online in 1997 and has been known as eHRAF World Cultures since 2008. Readers can retrieve a passage together with its source and surrounding text.^8,9^

**Table 1.** Comparative resources for the study of caregiving.

| **Resource** | **Unit and historical role** | **Role in the present study or in proposed follow-up** |
|---|---|---|
| Human Relations Area Files (HRAF) and eHRAF World Cultures | The HRAF consortium (1949) grew out of the Yale Cross-Cultural Survey (1935). Its online ethnographic collection indexes text passages by subject. | Ethnographic source for proposed independent coding of who noticed, approached, and comforted the child. The present analysis used existing ratings. |
| Ethnographic Atlas (EA) | Society-level classifications of subsistence, residence, and kinship. An antecedent of later comparative sampling. | Provides context for the construction of the SCCS and the interpretation of settlement and kinship categories. |
| Standard Cross-Cultural Sample (SCCS) | A sample of 186 societies with defined focal places and dates (1969). Later investigators added ratings, including infancy and early childhood codes (1971). | Source of society-level ratings for 30 hypotheses. Estimates were available for 28. Sample size varied by model. |
| Probability Sample Files (PSF) | A stratified random sample of 60 societies. One eligible society was selected randomly from each of 60 culture areas. | A possible independent sample for a follow-up study of ethnographic texts. |
| D-PLACE | A platform introduced in 2016 that links separately authored cultural datasets to geographic, linguistic, and environmental records. | Access to SCCS data, codebooks, and linked metadata. Matching ethnographic accounts also requires the focal place and date. |

D-PLACE, Database of Places, Language, Culture and Environment. EA and SCCS provide society-level codes. eHRAF World Cultures indexes ethnographic source texts.

The other tradition assigns comparable codes to features described in these accounts. The Ethnographic Atlas classified subsistence, residence, and kinship by society. In 1969, Murdock and White selected 186 societies for the Standard Cross-Cultural Sample (SCCS) and designated a focal place and period for each.^10^ Subsequent investigators contributed ratings of infant care and early childhood practices.^11^ The HRAF Probability Sample Files constitute a separate sample, with one eligible society selected at random from each of 60 culture areas.^12^ The Database of Places, Language, Culture and Environment (D-PLACE), launched in 2016, links comparative datasets to geographic, linguistic, and environmental records and now includes the SCCS.^13,14^ For example, an SCCS rating can indicate whether caregivers typically responded promptly and nurturantly to crying. Establishing the responder’s relationship to the child or how the child was soothed requires an account that describes the encounter at the relevant place and time.^15,16^

The clinical research project that funded this study examines the formation of attachment relationships when parents are absent and several people share care. In this exploratory phase, we asked which predictions about the organization of care could be evaluated using existing society-level ratings and which questions require observations of individual relationships. We considered 30 hypotheses in four domains and used the results to identify priorities for ethnographic and clinical investigation. No new eHRAF text coding or clinical intervention was undertaken in this phase.

## Methods

### Data sources and measures

The unit of analysis was the SCCS society at its designated place and period. The full sample comprised 186 societies, and coverage varied by item.^10^ In Barry and Paxson’s coding system, the transition from infancy to early childhood generally occurred at 12–18 months, and early childhood extended to approximately 4–5 years. Bodily restraint and contact were rated separately for the first months of life and for later infancy, beginning around the onset of crawling, typically at about 9 months. The father’s proximity to the child was rated on the same five-point scale during infancy (SCCS53) and early childhood (SCCS54). The anchors were distant (1), occasionally close (3), and regularly close (5).^11^ We refer to this measure as paternal proximity.

The response-to-crying item (SCCS31) incorporates both promptness and the character of care. Indifferent or punitive responses receive a score of 1, slow or perfunctory but nurturant responses a score of 2, and consistently prompt and nurturant responses a score of 5. A separate item (SCCS32) combines frequency and duration of crying. We used categories 4 and 5 to identify frequent crying in H22, and categories 3 and 5 to identify prolonged crying in H23.^11,17^ For H08 and H29, we classified weaning as forceful when SCCS39 indicated a severe method (codes 2, 4, or 6). The comparison group comprised codes 1, 3, 5, and 7. Training in self-reliance (SCCS306) and obedience (SCCS322) refers specifically to boys in the first half of childhood, an age band distinct from early childhood in the infant-care codes. The overall caretaker indifference item (SCCS516) records the frequency of indifferent responses by caregivers. We used it as a proxy for neglect.^17^

### Development of the hypotheses

On May 14, 2026, the investigators shared an exploratory report, R Markdown code, and studies of socioecological conditions and caregiving (Figure 1). Over approximately two months, the team refined candidate hypotheses by comparing preliminary findings with studies of shared care and attachment. By August 25, the investigators had used the SCCS definitions and literature on the Strange Situation Procedure to develop an analysis plan and prepare a secondary-data preregistration form for internal use. The study was not publicly preregistered.

**Figure 1.**
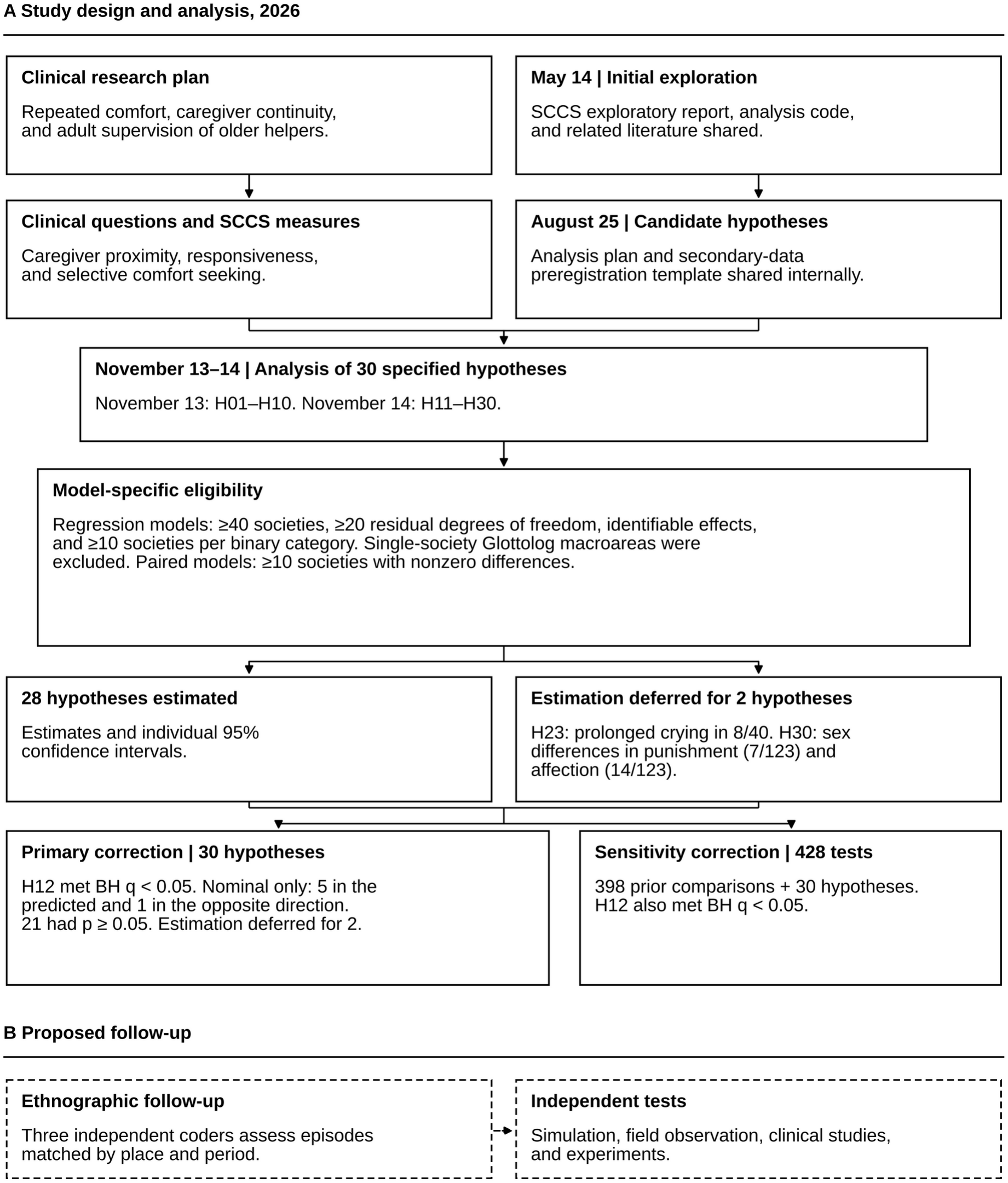
Study workflow from the clinical research plan to exploratory tests and proposed follow-up

The clinical project identified three phenomena of interest, namely repeated comforting by a particular caregiver, continuity of care when unrelated caregivers alternate, and adult supervision of older children who provide care. The SCCS does not identify the duration of parental absence for an individual child, the partner in a reunion, or the person who repeatedly provides comfort. We therefore selected society-level measures of principal caregivers and companions (SCCS55 and SCCS56), systematic absence of married men (SCCS715), and paternal proximity at two developmental stages.

Preliminary comparisons examined the definitions and coverage of bodily contact, infant carrying, nonmaternal relationships in infancy (SCCS51), and responsiveness to crying. Drawing on these comparisons and the literature, we specified H01–H10 on November 13 and H11–H30 on November 14. For each set, the target estimate and expected direction, where applicable, were recorded before its analysis. H12 was designated a descriptive comparison of paternal proximity across developmental stages. H30 specified competing predictions about whether punishment and affection would be concentrated in the same sex or in different sexes, assessed in a single two-sided test. For presentation, we grouped the hypotheses into four domains after analysis. Tables 2–5 give the predictions and estimates. Supplementary Tables S1–S4 give the rationale, design limitations, and proposed follow-up for each hypothesis. Supplementary Table S5 lists the 45 SCCS variables used in H01–H30 and identifies two additional ratings from the preliminary warmth–hostility comparisons. In the tables and figures, “nonmaternal care” denotes the SCCS ratings of nonmaternal relationships in infancy (SCCS51) or early childhood (SCCS52).

**Table 2.** Exploratory hypotheses and estimates for ecological conditions and caregiving.

| **ID** | **Prediction or comparison** | **Type<br>Sign** | **n** | **Estimate<br>[95% CI]** | **p** | **BH q** |
|---|---|---|---|---|---|---|
| H01 | Nonmaternal care buffers shortage-related reductions in crying responsiveness. | b×<br>+ | 76 | −0.149<br>[−0.438, 0.140] | 0.308 | 0.712 |
| H02 | Acute threats predict higher responsiveness relative to chronic shortage. | Δb<br>+ | 56 | 0.445<br>[−0.139, 1.030] | 0.132 | 0.441 |
| H03 | Nonmaternal care buffers the association of women’s production with hostility. | b×<br>− | 87 | −0.019<br>[−0.289, 0.251] | 0.887 | 1.000 |
| H04 | Settlement predicts less bodily contact relative to crying responsiveness.<br>Permanent settlement 50, other 34. | Δb<br>− | 84 | −0.148<br>[−0.626, 0.329] | 0.538 | 0.897 |
| H05 | Food storage buffers shortage-related reductions in responsiveness. | b×<br>+ | 78 | −0.295<br>[−0.549, −0.040] | 0.024 | 0.119 |
| H06 | Nonmaternal care predicts greater responsiveness in matrilocal than patrilocal societies.<br>Matrilocal 22, patrilocal 62. | b×<br>+ | 84 | −0.192<br>[−0.700, 0.317] | 0.455 | 0.802 |
| H07 | Nonparental care buffers the association of men’s absence with neglect.<br>Current absence 26, no absence 23. | b×<br>− | 49 | −0.070<br>[−0.949, 0.809] | 0.873 | 1.000 |
| H09 | External warfare relates more strongly to caregiver control than to hostility. | Δb<br>+ | 77 | −0.041<br>[−0.410, 0.327] | 0.824 | 1.000 |
| H26 | Shortage relates more strongly to neglect than to hostility. | Δb<br>+ | 70 | 0.002<br>[−0.284, 0.287] | 0.992 | 1.000 |
| H27 | External warfare relates more strongly to hostility than to caretaker indifference. | Δb<br>+ | 67 | 0.012<br>[−0.407, 0.430] | 0.956 | 1.000 |
| H28 | Pathogen burden relates more strongly to disease protection than to responsiveness. | Δb<br>+ | 100 | −0.055<br>[−0.657, 0.547] | 0.857 | 1.000 |

b×, interaction coefficient. Δb, difference between standardized slopes (first association minus second association). In H04, the contrast is contact minus responsiveness. Higher SCCS31 values indicate greater responsiveness. In H05, the observed interaction was opposite to the predicted buffering effect. Neglect denotes caretaker indifference (SCCS516). Covariates include annual mean temperature (AnnualMeanTemperature, CCSM ecoClimate, 1900–1949) in H04 and H28, and internal warfare in H09 and H27. SCCS, Standard Cross-Cultural Sample. CCSM, Community Climate System Model. Signs indicate predicted directions. Regression models include Glottolog macroarea fixed effects and use heteroskedasticity-consistent type 3 (HC3) standard errors. n, number of societies. CI, individual unadjusted confidence interval. BH q, Benjamini–Hochberg adjusted p value across 30 hypotheses. See Supplementary Table S1 for model variables, rationale, limitations, and proposed follow-up. Supplementary Table S5 lists the codebook titles.

**Table 3.** Exploratory hypotheses and estimates for caregiver roles and developmental transitions.

| **ID** | **Prediction or comparison** | **Type<br>Sign** | **n** | **Estimate<br>[95% CI]** | **p** | **BH q** |
|---|---|---|---|---|---|---|
| H08 | Nonmaternal care predicts less forceful weaning.<br>Forceful weaning 31, other 106. | ΔP<br>− | 137 | −0.004<br>[−0.080, 0.072] | 0.918 | 1.000 |
| H10 | Crying responsiveness is lower with child than adult family caregivers or companions.<br>Child 29, adult family 52. | Δz<br>− | 81 | 0.054<br>[−0.464, 0.572] | 0.836 | 1.000 |
| H11 | Paternal proximity predicts greater crying responsiveness. | b<br>+ | 94 | 0.220<br>[0.001, 0.438] | 0.049 | 0.211 |
| H12 | Paternal proximity is higher in early childhood than in infancy. | Δscore<br>+ | 139 | 0.367<br>[0.263, 0.471] | <0.001 | <0.001 |
| H13 | Weaning ends earlier where older children are primary caregivers or companions.<br>Older children 44, adults 23. | Δz<br>− | 67 | −0.731<br>[−1.242, −0.220] | 0.006 | 0.087 |
| H14 | Nonparental discipline predicts more hostile caregiving. | b<br>+ | 50 | 0.241<br>[−0.127, 0.609] | 0.194 | 0.529 |
| H15 | Female concentration of care predicts greater maternal relative to paternal warmth. | b[M−P]<br>+ | 48 | 0.091<br>[−0.238, 0.419] | 0.581 | 0.917 |

b, rank-standardized slope. Δz, adjusted difference in rank-standardized outcome scores (first group minus second group). ΔP, probability change per unit of the rank-standardized predictor. Δscore, paired difference on the five-point scale (early childhood minus infancy). For b[M−P], maternal minus paternal warmth was divided by the pooled standard deviation. H12 was a descriptive comparison (p = 1.01 × 10<sup>−10</sup>, q = 3.02 × 10<sup>−9</sup>). Covariates include age at weaning (H08), nonmaternal care (H10, H11, H13), and nonparental care and authority (H14). Signs indicate predicted directions. Regression models include Glottolog macroarea fixed effects and use heteroskedasticity-consistent type 3 (HC3) standard errors. n, number of societies. CI, individual unadjusted confidence interval. BH q, Benjamini–Hochberg adjusted p value across 30 hypotheses. See Supplementary Table S2 for model variables, rationale, limitations, and proposed follow-up. Supplementary Table S5 lists the codebook titles.

**Table 4.**
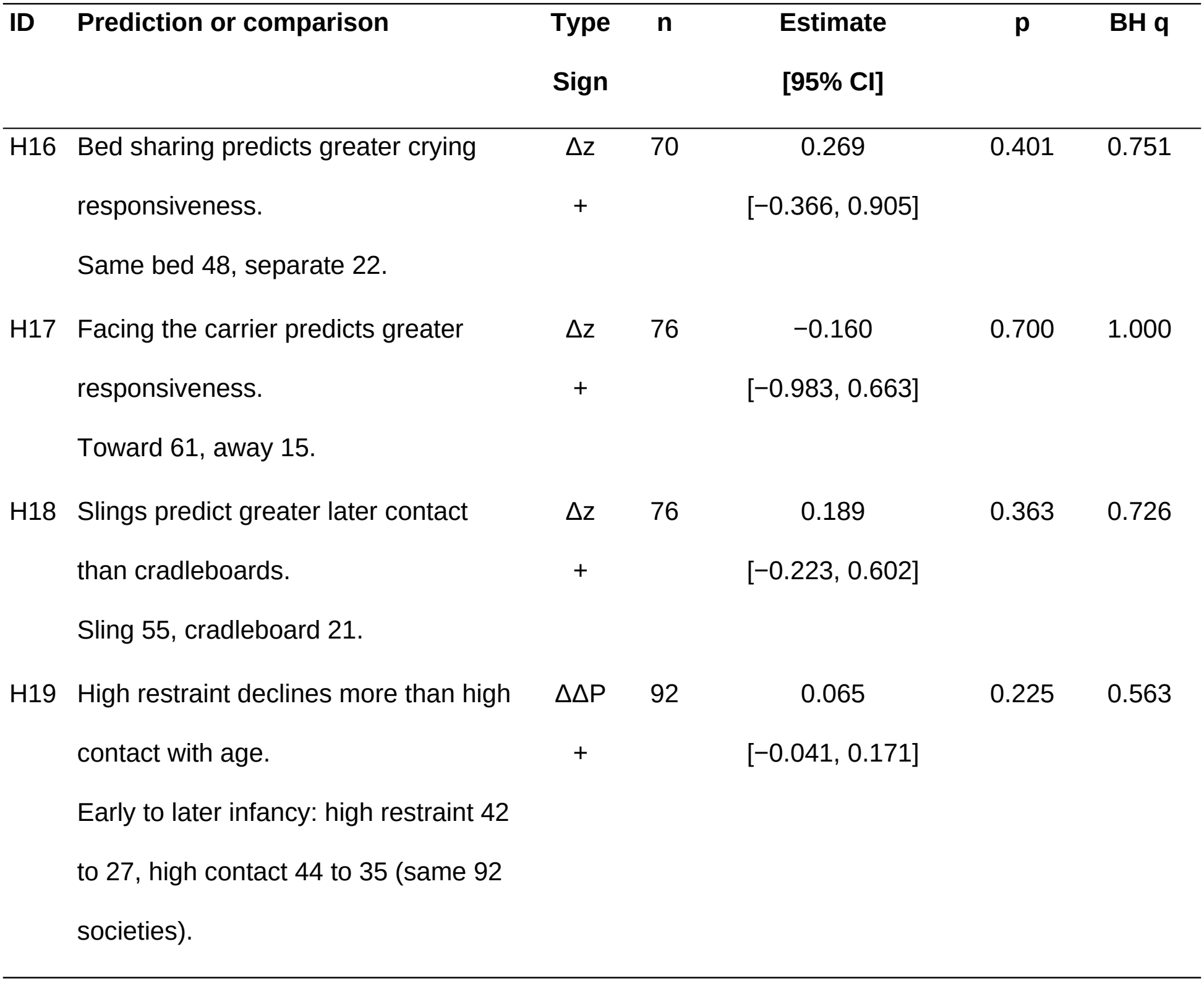
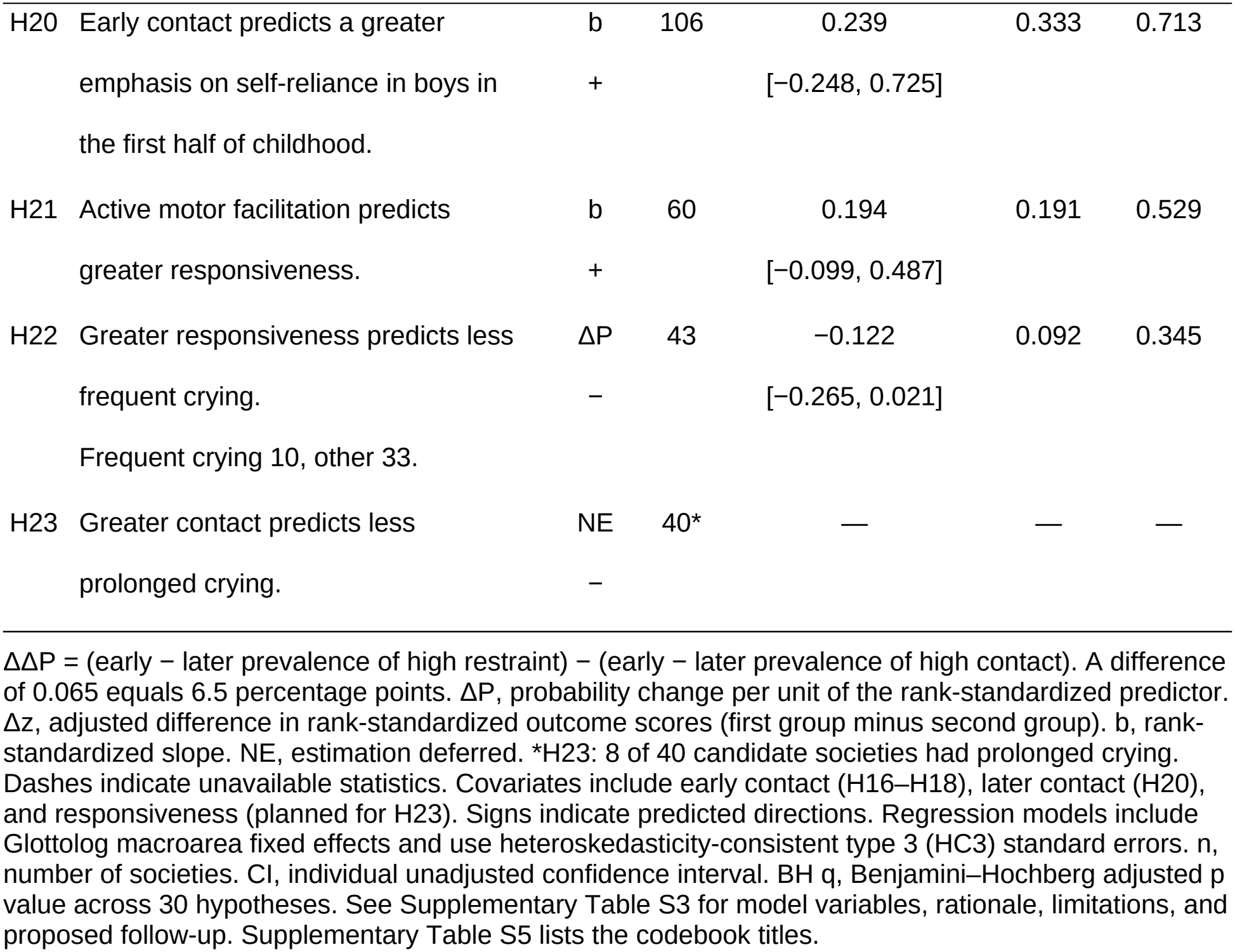
Exploratory hypotheses and estimates for physical access and responsiveness.

**Table 5.**
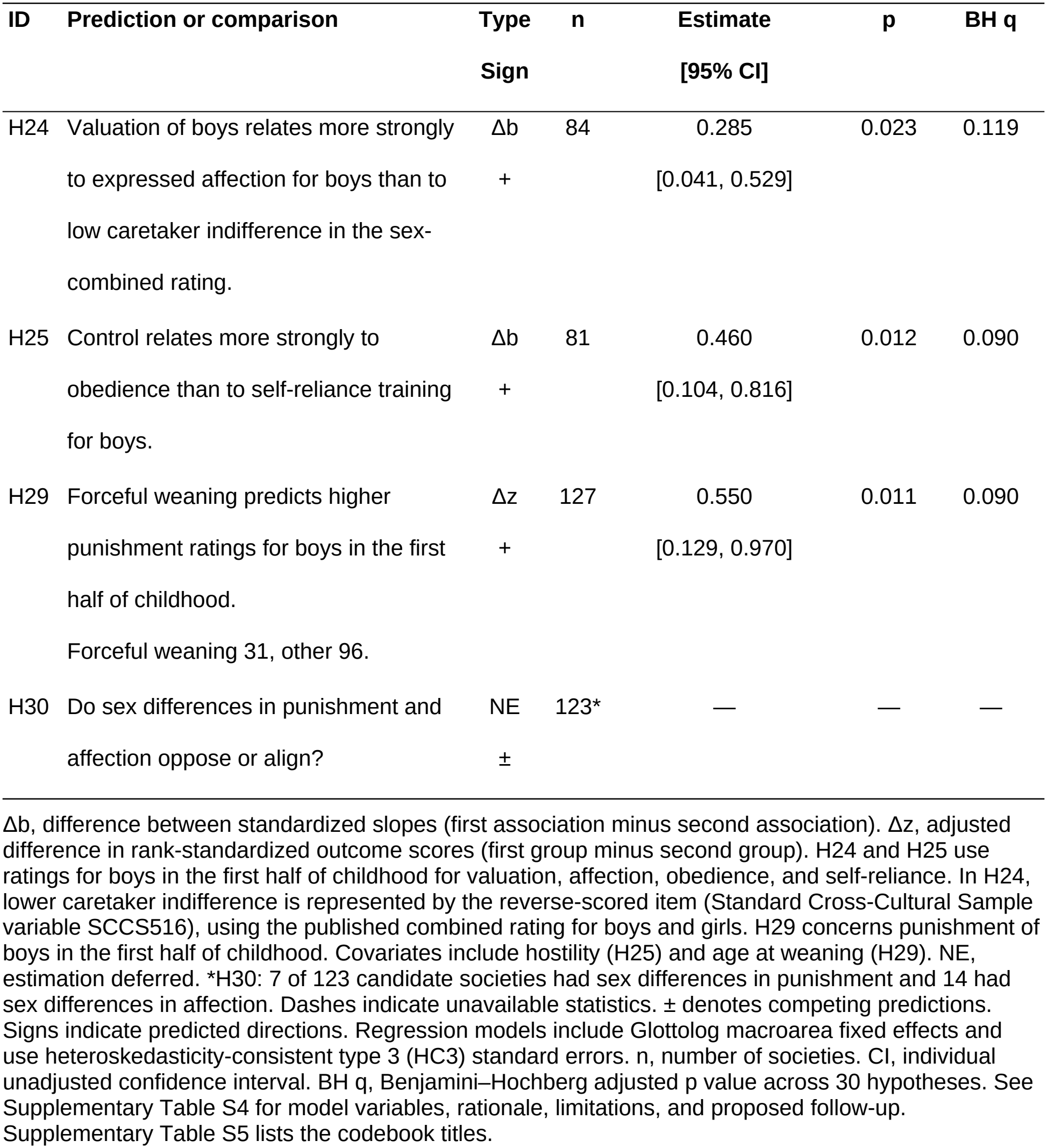
Exploratory hypotheses and estimates for affection, socialization, and discipline. Δb, difference between standardized slopes (first association minus second association). Δz, adjusted difference in rank-standardized outcome scores (first group minus second group). H24 and H25 use ratings for boys in the first half of childhood for valuation, affection, obedience, and self-reliance. In H24, lower caretaker indifference is represented by the reverse-scored item (Standard Cross-Cultural Sample variable SCCS516), using the published combined rating for boys and girls. H29 concerns punishment of boys in the first half of childhood. Covariates include hostility (H25) and age at weaning (H29). NE, estimation deferred. *H30: 7 of 123 candidate societies had sex differences in punishment and 14 had sex differences in affection. Dashes indicate unavailable statistics. ± denotes competing predictions. Signs indicate predicted directions. Regression models include Glottolog macroarea fixed effects and use heteroskedasticity-consistent type 3 (HC3) standard errors. n, number of societies. CI, individual unadjusted confidence interval. BH q, Benjamini–Hochberg adjusted p value across 30 hypotheses. See Supplementary Table S4 for model variables, rationale, limitations, and proposed follow-up. Supplementary Table S5 lists the codebook titles.

| **ID** | **Prediction or comparison** | **Type<br>Sign** | **n** | **Estimate<br>[95% CI]** | **p** | **BH q** |
|---|---|---|---|---|---|---|
| H24 | Valuation of boys relates more strongly to expressed affection for boys than to low caretaker indifference in the sex-combined rating. | Δb<br>+ | 84 | 0.285<br>[0.041, 0.529] | 0.023 | 0.119 |
| H25 | Control relates more strongly to obedience than to self-reliance training for boys. | Δb<br>+ | 81 | 0.460<br>[0.104, 0.816] | 0.012 | 0.090 |
| H29 | Forceful weaning predicts higher punishment ratings for boys in the first half of childhood.<br>Forceful weaning 31, other 96. | Δz<br>+ | 127 | 0.550<br>[0.129, 0.970] | 0.011 | 0.090 |
| H30 | Do sex differences in punishment and affection oppose or align? | NE<br>± | 123* | — | — | — |

Solid boxes show work completed in 2026. Dashed boxes show proposed research. The primary Benjamini–Hochberg (BH) correction covered 30 hypotheses. The sensitivity analysis added 398 prior comparisons. SCCS, Standard Cross-Cultural Sample.

### Statistical analysis

Each model included societies with complete data for its variables. Before ranking, we treated codes 0 and 8 as missing for SCCS1684 and SCCS1685, and codes 0 and 88 as missing for SCCS1649 and SCCS1650. Code 8 is a valid ordinal rating for the latter two variables (Supplementary Table S5). Within each analytic sample, ordinal measures were ranked and standardized to a mean of zero and standard deviation of one. Binary predictors were coded 0 or 1 and centered on their means within each analytic sample without rescaling. Binary outcomes retained their 0/1 coding. Interaction models included both main effects. Regression models included fixed effects for the six Glottolog macroareas assigned by language, where represented. We calculated two-sided p values and individual 95% confidence intervals (CIs) from heteroskedasticity-consistent type 3 (HC3) standard errors and a t distribution with residual degrees of freedom. H04 and H28 also included annual mean temperature (AnnualMeanTemperature), a linked environmental covariate from the 1900–1949 Community Climate System Model ecoClimate baseline. This period need not coincide with the focal ethnographic period.

For H12 and H19, we calculated a difference within each society and estimated its mean in an intercept-only model. H12 subtracted the infancy paternal proximity score from the early childhood score. H19 compared the decline from early to later infancy in the proportion of societies rated high on bodily restraint with the corresponding decline in high bodily contact. High ratings comprised categories 4 and 5 of the respective items (SCCS24–27). For contact, these categories indicate contact for more than half the time or nearly continuous contact. Both proportions used the same denominator of societies with all four ratings. We report their difference in percentage points.

H08 and H22 used linear probability models. H02 compared two predictor coefficients from the same model. H04, H09, and H24–H28 used the within-society difference between two standardized outcome scores as the dependent variable. H15 used the difference between maternal and paternal warmth, rated on a common scale, divided by the pooled standard deviation. Regression models required at least 40 societies, 20 residual degrees of freedom, estimable coefficients and HC3 standard errors, and at least 10 societies in each category of a binary variable. Macroareas represented by a single society were excluded from regression models. Paired comparisons retained all macroareas without geographic adjustment and required at least 10 nonzero differences.

The primary criterion was a Benjamini–Hochberg adjusted p value (q) below 0.05 across the family of 30 hypotheses.^18^ For H23 and H30, the data did not meet the estimation criteria. We assigned p = 1 solely for the multiplicity calculation to preserve the family size of 30. A broader sensitivity analysis combined 398 distinct prior comparisons in the same dataset with the 30 hypotheses reported here (428 tests).

Other checks used original scores, language-family-clustered inference, leave-one-macroarea-out analyses, and wild bootstrap inference. For H12, we also examined the signs of nonzero differences and the influence of individual societies.

### Software, use of artificial intelligence, and ethics

Analyses used Python 3.12 with NumPy, pandas, and SciPy. Figures were prepared in Matplotlib 3.10.8. ChatGPT (Astra 6.2 Ultra, OpenAI) and Codex (OpenAI) assisted with literature searches, hypothesis specification, analysis code, numerical checks, and translation and proofreading of the English manuscript. The investigators checked the translation against the Korean text and the primary estimates against independently written code applied to the same data. Values in the tables and figures prepared with ChatGPT were verified against the archived results. Claude (Anthropic) assisted with editorial review of the English text, tables, and figures.

The Institutional Review Board of the National Center for Mental Health determined on March 12, 2026, that the study was exempt from review (No. 116271-2026-07). The study used published society-level ratings and involved no contact with participants or collection of identifiable records.

## Results

### Initial exploration and analytic samples

Early-infant bodily restraint and bodily contact were rated in 131 and 121 societies, respectively. Responsiveness to crying was available for 103 societies and amount of crying for 47. Among societies with data on responsiveness and principal infant caregivers or companions, the median responsiveness score was 4 in each of three groups, comprising children (29 societies), adult family members (53), and other caregivers (9). This score indicates a generally prompt, nurturant response. The adjusted H10 comparison included 52 societies in the adult-family group. None of six preliminary comparisons involving shared care met the multiplicity criterion for that earlier set of tests. In the preliminary exploration, warmth and hostility had rank correlations of −0.421 for mothers (31 societies, SCCS483 and SCCS495) and −0.519 for caregivers overall (84 societies, SCCS492 and SCCS504). The two samples shared 30 societies.

Of 30 specified hypotheses, 28 met the estimation criteria, with 43–139 societies per model. Only H12 met the primary adjusted threshold. Six additional tests had nominal p < 0.05. Five estimates (H11, H13, H24, H25, and H29) had the predicted sign, and one (H05) had the opposite sign. The other 21 estimable hypotheses had p ≥ 0.05. Figures 2–5 show the estimates and their uncertainty within each domain.

**Figure 2.**
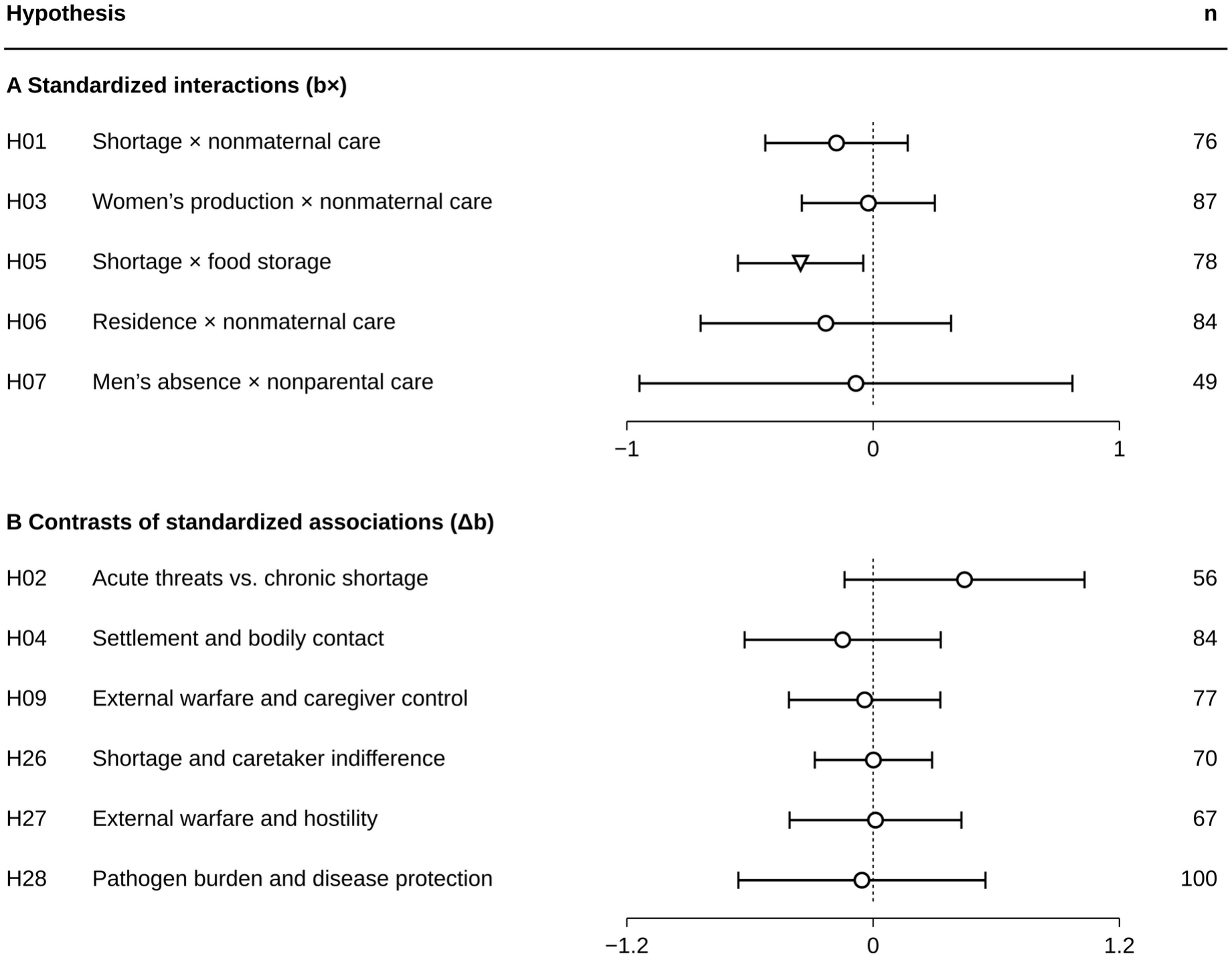
Estimates and individual 95% confidence intervals for ecological conditions and caregiving. Panel A shows interactions and panel B shows differences between associations. H05 was opposite to the predicted buffering effect. Caretaker indifference (Standard Cross-Cultural Sample variable SCCS516) is the proxy for neglect. Points and bars show estimates and individual, unadjusted 95% confidence intervals. The dashed line marks zero. Axis ranges differ by panel. A filled circle denotes q < 0.05 after Benjamini–Hochberg correction across 30 hypotheses. Among other estimates, an open diamond denotes nominal p < 0.05 in the predicted direction, an open inverted triangle denotes nominal p < 0.05 in the opposite direction, and an open circle denotes p ≥ 0.05. n, number of societies.

**Figure 3.**
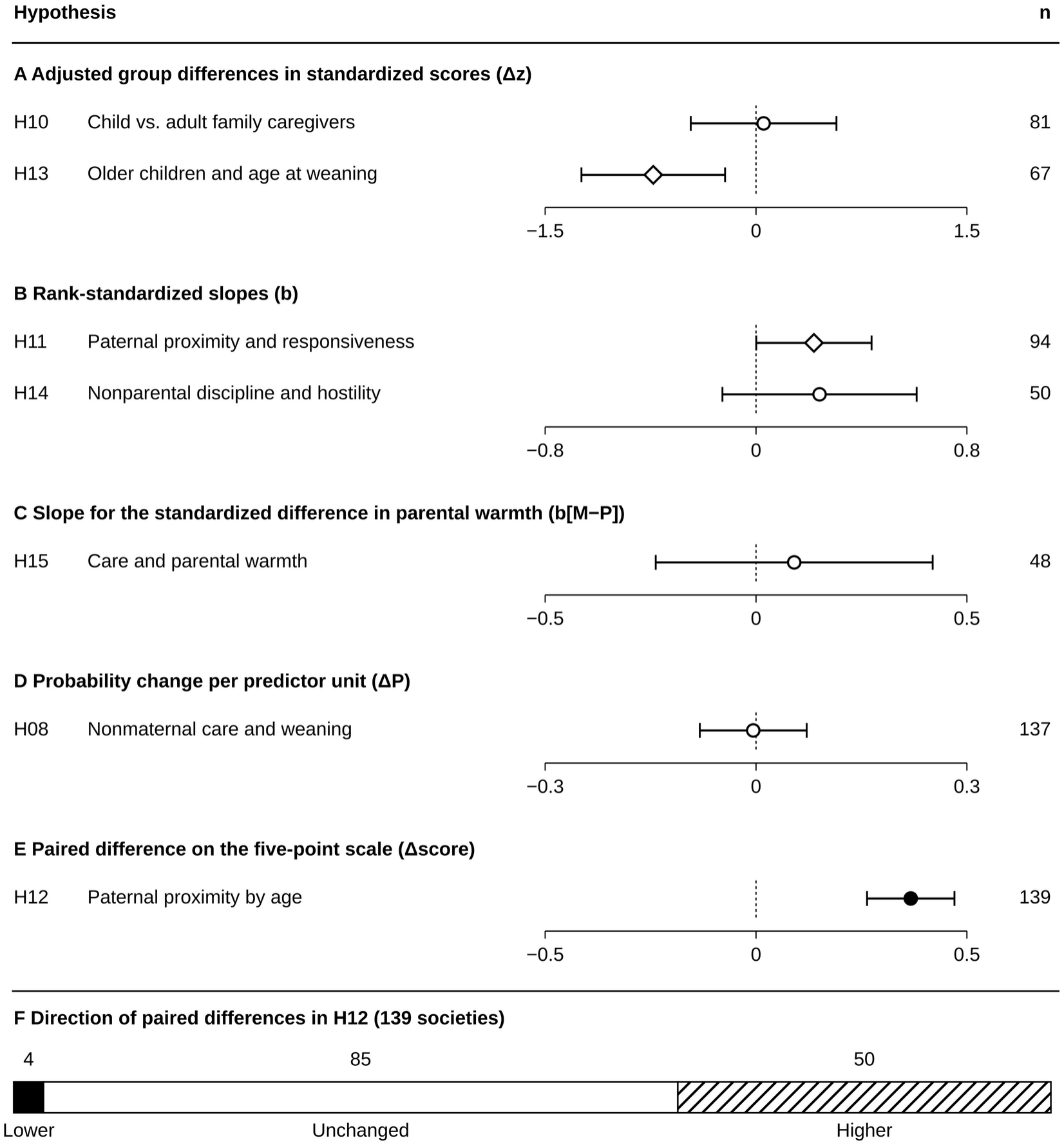
Estimates and individual 95% confidence intervals for caregiver roles and developmental transitions. Panel E shows early childhood minus infancy on the original five-point scale. Panel F counts societies with lower (black), unchanged (white), or higher (hatched) ratings in early childhood. The ratings describe age groups within societies. In panel B, the lower confidence limit for H11 is 0.001. Points and bars show estimates and individual, unadjusted 95% confidence intervals. The dashed line marks zero. Axis ranges differ by panel. A filled circle denotes q < 0.05 after Benjamini–Hochberg correction across 30 hypotheses. Among other estimates, an open diamond denotes nominal p < 0.05 in the predicted direction, an open inverted triangle denotes nominal p < 0.05 in the opposite direction, and an open circle denotes p ≥ 0.05. n, number of societies.

**Figure 4.**
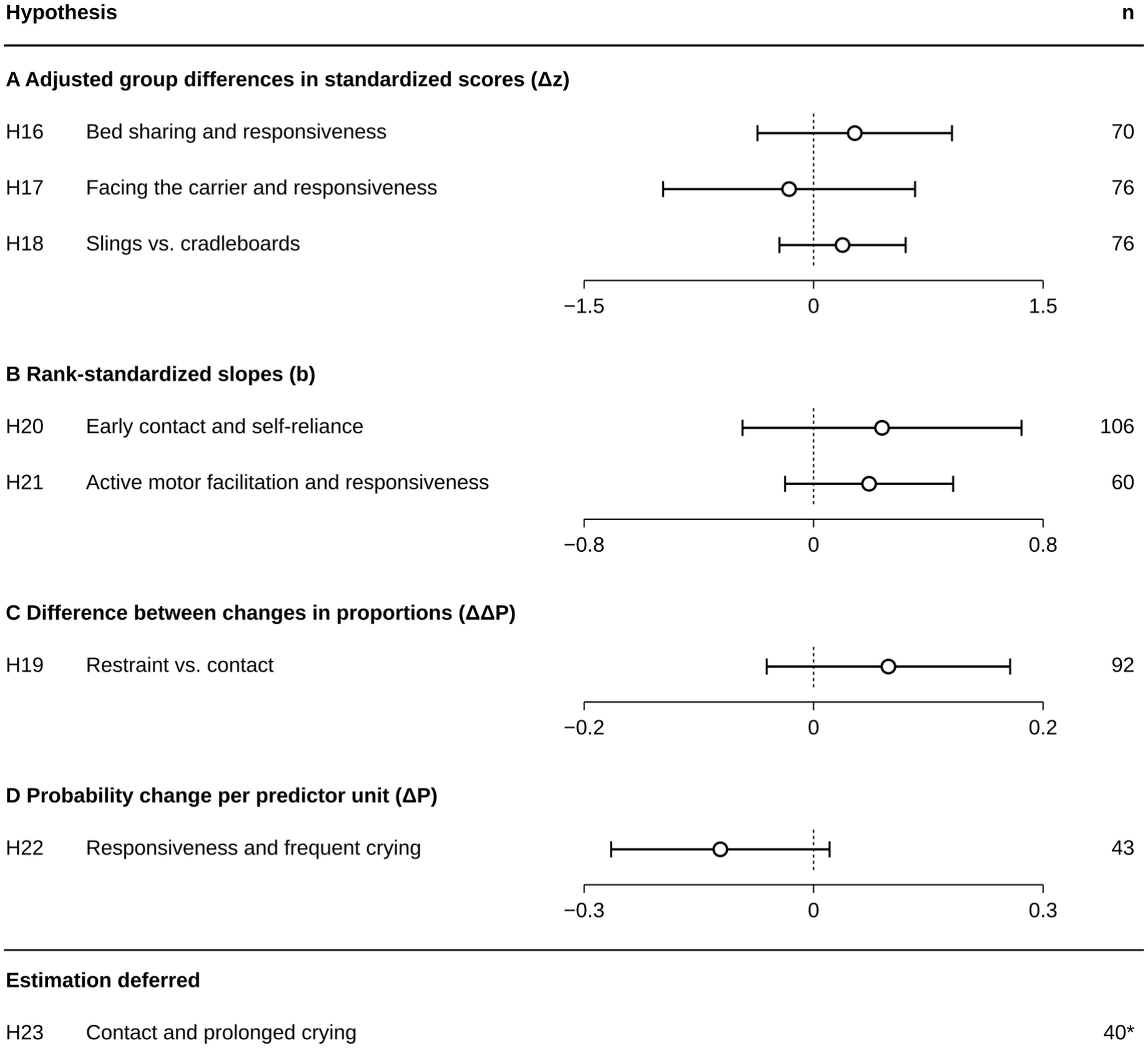
Estimates and individual 95% confidence intervals for physical access and responsiveness. *Estimation deferred for H23. Of 40 candidate societies, 8 were in the prolonged-crying category. In panel C (ΔΔP), 0.10 equals 10 percentage points. Points and bars show estimates and individual, unadjusted 95% confidence intervals. The dashed line marks zero. Axis ranges differ by panel. A filled circle denotes q < 0.05 after Benjamini–Hochberg correction across 30 hypotheses. Among other estimates, an open diamond denotes nominal p < 0.05 in the predicted direction, an open inverted triangle denotes nominal p < 0.05 in the opposite direction, and an open circle denotes p ≥ 0.05. n, number of societies.

**Figure 5.**
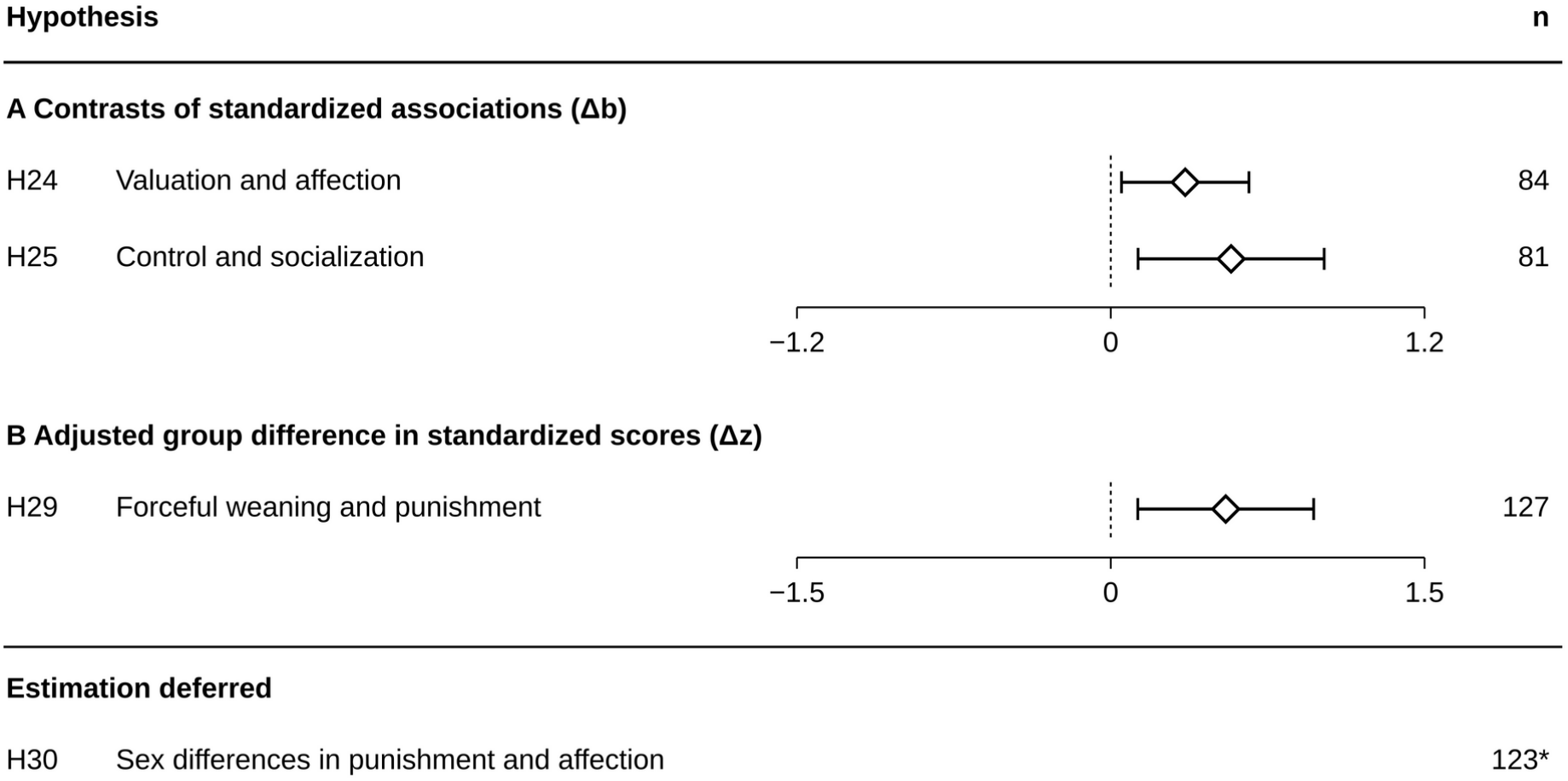
Estimates and individual 95% confidence intervals for affection, socialization, and discipline. *Estimation deferred for H30. Of 123 candidate societies, 7 had sex differences in punishment and 14 had sex differences in affection. Points and bars show estimates and individual, unadjusted 95% confidence intervals. The dashed line marks zero. Axis ranges differ by panel. A filled circle denotes q < 0.05 after Benjamini–Hochberg correction across 30 hypotheses. Among other estimates, an open diamond denotes nominal p < 0.05 in the predicted direction, an open inverted triangle denotes nominal p < 0.05 in the opposite direction, and an open circle denotes p ≥ 0.05. n, number of societies.

### Ecological conditions and caregiving

None of the 11 ecological hypotheses met the adjusted threshold (Table 2, Figure 2). H05 predicted that stored food surplus (SCCS21) would buffer the association between chronic resource shortage (SCCS1685) and lower responsiveness to crying. The interaction was negative (n = 78, coefficient −0.295, 95% CI −0.549 to −0.040, p = 0.024, q = 0.119). None of the 16 societies in the highest storage category had severe shortage. For H07, the estimated interaction between systematic male absence and nonparental involvement in care (SCCS361) was too imprecise to establish the direction of their joint association with caretaker indifference (n = 49, −0.070, 95% CI −0.949 to 0.809).

The slopes for chronic shortage differed little between caretaker indifference and hostility (H26, indifference minus hostility 0.002, 95% CI −0.284 to 0.287). After adjustment for internal warfare, the hostility-minus-indifference slope contrast for external warfare was 0.012 (H27, 95% CI −0.407 to 0.430). The data also offered little support for a stronger association of pathogen burden with protection against childhood illness than with responsiveness to crying (H28, difference −0.055, 95% CI −0.657 to 0.547).

### Caregiver roles and developmental transitions

Among 139 societies with ratings for both stages, mean paternal proximity was 3.072 in infancy and 3.439 in early childhood on the five-point scale (H12, Table 3). The mean paired difference was 0.367 points (95% CI 0.263 to 0.471, q < 0.001). Early childhood ratings were higher in 50 societies, the same in 85, and lower in 4 (Figure 3E and F). The sign test excluding ties gave p < 0.001. The 95% CI was 0.2630 to 0.4708 points with clustering by language family, compared with 0.2633 to 0.4705 in the primary model. Every leave-one-society-out and leave-one-macroarea-out estimate was positive, and q remained below 0.001 after correction across 428 comparisons. Paternal proximity in infancy was positively associated with crying responsiveness after adjustment for nonmaternal relationships, but this association did not meet the adjusted threshold (H11, n = 94, 0.220, 95% CI 0.001 to 0.438, p = 0.049, q = 0.211).

H13 compared societies where the principal caregiver or companion in early childhood was an older child (44 societies, SCCS56 categories 4–6) or an adult (23, categories 7–9). Societies in the peer categories (1–3) were excluded. After adjustment for nonmaternal relationships in early childhood and macroarea, the age at the end of weaning fell in a lower category in the older-child group (standardized rank difference −0.731, 95% CI −1.242 to −0.220, p = 0.006, q = 0.087). This difference cannot be converted into months. After Eurasia was omitted, the estimate retained its sign and the nominal p value was 0.069.

### Physical access and responsiveness

Among the 92 societies with all four ratings, high bodily restraint declined from 42 societies (45.7%) in early infancy to 27 (29.3%) in later infancy. High bodily contact declined from 44 (47.8%) to 35 (38.0%). The decline in high restraint exceeded that in high contact by 6.5 percentage points (H19, 95% CI −4.1 to 17.1 percentage points, q = 0.563, Table 4, Figure 4C). Intervals also included zero for the association of facing the carrier with crying responsiveness (H17), and for the difference in later bodily contact between sling and cradleboard use (H18). The carrier-facing code (SCCS30) identifies a position that permits face-to-face contact. It provides no observation of actual gaze exchange. Prolonged crying was recorded in only 8 of the 40 candidate societies for H23, below the minimum of 10 for that outcome category.

### Affection, socialization, and discipline

Expressed affection toward boys rose more steeply with the societal valuation of boys (slope 0.562) than did reverse-scored caretaker indifference (slope 0.277). The difference was 0.285 (H24, n = 84, 95% CI 0.041 to 0.529, p = 0.023, q = 0.119, Table 5, Figure 5A). Valuation and affection were rated for boys in the first half of childhood. The indifference item uses the published sex-combined rating for caregivers overall (SCCS516).

After adjustment for age at the end of weaning, ratings of corporal punishment of boys were higher in societies with forceful weaning (H29, n = 127, standardized rank difference 0.550, 95% CI 0.129 to 0.970, p = 0.011, q = 0.090). The direction was unchanged when Africa or Papunesia was omitted, although nominal p values rose to 0.067 and 0.064, respectively. After adjustment for hostility, caregiver control was more closely associated with obedience training than with self-reliance training for boys (H25, n = 81, slope difference 0.460, 95% CI 0.104 to 0.816, p = 0.012, q = 0.090). The corresponding p values were 0.063 with language-family clustering and 0.157 with a language-family wild bootstrap.

Among the 123 candidate societies for H30, 14 showed sex differences in affection, but only 7 showed sex differences in punishment. This precluded estimation of the association between the two differences.

## Discussion

Paternal proximity was rated higher in early childhood than in infancy within the same society. Most societies had the same rating at both stages. Among those in which the rating differed, 50 of 54 placed fathers closer to children in early childhood. These records describe age-graded caregiving practices. They do not follow a particular father and child through a developmental transition or identify whom the child sought when distressed. Earlier cross-cultural work on paternal investment also used the SCCS, which limits its value as independent replication.^19^ In a study of 92 father–child dyads among the Tsimane in Bolivia and on Tanna Island in Vanuatu, more frequent father–child play as reported by mothers was associated with greater attachment security to fathers.^20^ Jointly measuring proximity, the activity shared, and the child’s response to a particular person would make the relational significance of paternal proximity more readily interpretable.

The pattern of estimates also reflects differences in study design. H12 paired two ratings obtained on the same scale across 139 societies. H07 estimated an interaction in 49 societies and yielded a wide interval. These findings offer little basis for ranking paternal proximity and nonparental care by their importance to children. The observed storage-by-shortage interaction in H05 was opposite to the predicted buffering effect, and severe shortage was absent from the highest storage category. A multigenerational cohort study of families in Cebu, Philippines, likewise found no consistent association of environmental harshness or unpredictability with reliance on other caregivers.^21^ A more direct test would document which household members take up subsistence work during a shortage, which are available to respond to an infant, and whether this allocation changes when the shortage ends.

### Priorities for ethnographic follow-up

The first priority concerns the distinction between publicly expressed affection and responses to distress. In H24, valuation and affection were both rated for boys, and their association was nominally stronger than the association with reverse-scored indifference. The affection item (SCCS469) records expressions of affection and interest without specifying who else was present.^17^ Likewise, caretaker indifference does not identify a specific response to a child’s distress. One account from rural Punjab, Pakistan, describes visitors who held a baby and accompanied praise of the child’s appearance with a blessing against the evil eye.^22^ Such an account suggests that beliefs about others’ attention may influence how praise is expressed as well as whether it occurs. Belief in the evil eye was outside the 30 hypotheses and is the subject of the first focused follow-up. An ethnographic test of specificity would compare the association of evil-eye beliefs with restraint in public praise and their association with comfort provided during distress. Ethnographic coding would distinguish who was present, whether praise was withheld or accompanied by a blessing, and how caregivers responded to distress. Similar, precisely estimated associations with both behaviors would weigh against the proposed specificity.

The second priority concerns the role of older children around weaning. An earlier study of 58 SCCS societies found that weaning ended earlier where nonparental care was available.^23^ In H13, the lower rank for age at weaning in societies with older-child caregivers or companions did not meet the adjusted threshold. The cross-sectional ratings cannot establish whether older children began to provide more care after weaning or whether their involvement facilitated earlier weaning. Accounts of the same child before and after weaning could distinguish a change in playmate from a transfer of responsibility for supervision or comfort, and identify the kin relationship of each person involved.

The third priority, informed by H07 on male absence and H12 on paternal proximity, is continuity of comfort across caregiver changes. Neither comparison identifies an individual child’s comfort provider. The same number of caregivers may be available in a household where coresident relatives routinely share care and in one where a replacement caregiver arrives during a parent’s prolonged absence. The child’s opportunity to return to a familiar caregiver can nevertheless differ. Records of the reason for and duration of absence, whom the child approached, and who actually responded during the same episode could distinguish continued access to a particular person from continued availability of care across several people.

### Limitations and clinical implications

Even when society names match, an eHRAF account may concern a different village or period from the SCCS focal setting.^16^ Within one village, a fieldworker accompanying adults during subsistence work and one observing caregivers beside a child would encounter different events. Coding an unmentioned response as a failure to comfort would overestimate nonresponse whenever the observer had no opportunity to witness the signal or its aftermath.

Missingness and eligibility criteria produced different samples across hypotheses. No society appeared in all 28 estimable analyses, limiting attempts to combine their findings into a single developmental trajectory. Macroarea adjustment and language-family sensitivity analyses cannot fully account for shared history, contact between neighboring societies, or correlated rating errors when several items draw on the same observer. Extending the multiple-testing correction to prior comparisons does not remove the influence of earlier access to the data on hypothesis selection. Attributing a society-level association to individual children would risk an ecological fallacy.^24^

For ethnographic follow-up, three coders could independently examine the same episodes in accounts matched to the SCCS focal place and period. Coding the child’s signal, the person approached, the responder and response, and any reunion would allow disagreements to be traced to particular passages. Coders would distinguish observed behavior from statements about customary practice and compare their readings with independent field accounts and local participants’ explanations where available. Text analysis likewise requires identifying the speaker and the action to which a negative statement refers. Where an account uses only a kin term for several individuals or leaves long intervals between observations, simulations could assess how caregiver turnover and missed episodes affect the identification of repeated responses. Repeated field observations around weaning could establish when play partners and comfort providers change.

In Korean residential group homes, naturally occurring nighttime distress provides a setting in which these questions can be examined prospectively. Observers could record whom the child approached, who responded, time to settling, and whether the same caregiver responded again after a shift change. A caregiver working frequent night shifts has more opportunities to be approached. Duty rosters and observations of who was actually available during each episode would therefore be needed to estimate selective comfort seeking. Once interobserver agreement and associations with caregiver-specific attachment assessments have been established, continuity of comfort could be compared across staffing and handover arrangements.

Of 30 exploratory hypotheses, only the descriptive comparison of paternal proximity across developmental stages met the adjusted criterion. For the clinical project, the next question is whether a child can repeatedly seek and receive comfort from a particular caregiver as care is shared or caregivers change. That question can be tested by observing the same child across episodes, with explicit measures of who was present, whom the child approached, and who responded.

## Supplementary Materials

Supplementary Tables S1–S4 give the predictions, variables, rationale, estimates or reasons for deferred estimation, and proposed follow-up for all 30 hypotheses. Supplementary Table S5 lists the 45 SCCS variables used in H01–H30, two additional preliminary comparison variables, and the linked environmental covariate from ecoClimate.^25^

## Availability of Data and Material

The SCCS data and codebook are publicly available through D-PLACE (https://d-place.org/contributions/SCCS). Variable definitions and permitted categories were checked against release v3.3 (https://doi.org/10.5281/zenodo.18223072). The analysis used a wide-format working file that also contained linked covariates. Its source release could not be identified from the archived file. Supplementary Table S5 gives its SHA-256 checksum. Inquiries about the analysis scripts may be directed to the corresponding author.

## Author Contributions

Conceptualization: Hanson Park and Jungwon Choi. Methodology: Hanson Park and Jihun Kwon. Investigation and data curation: Jihun Kwon. Formal analysis: Hanson Park (primary analyses of the 30 hypotheses) and Jihun Kwon (initial exploratory analyses and statistical processing). Project administration and supervision: Jungwon Choi. Writing – original draft: Hanson Park (English manuscript) and Jihun Kwon (initial draft of the Introduction). Writing – review and editing: Hanson Park and Jungwon Choi. All authors approved the public posting of this preprint.

## Acknowledgments

The authors used ChatGPT (Astra 6.2 Ultra, OpenAI) to draft and edit the Korean manuscript and used ChatGPT and Codex (OpenAI) to translate and proofread the English text. Gemini (Google) and Claude (Fable 5.2, Anthropic) provided feedback on the organization, wording, and interpretation of the Korean manuscript. The authors used Gemini 4 Carbon for the final review of the Korean text and Claude to review the English text, tables, and figures. The authors evaluated the suggested revisions and take responsibility for the analyses, interpretation, and final manuscript.

## References

1. Smyke AT, Zeanah CH, Fox NA, Nelson CA, Guthrie D. Placement in foster care enhances quality of attachment among young institutionalized children. Child Dev 2010;81:212–223.

2. Dagan O, Schuengel C, Verhage ML, van IJzendoorn MH, Sagi-Schwartz A, Madigan S, et al. Configurations of mother-child and father-child attachment as predictors of internalizing and externalizing behavioral problems: an individual participant data (IPD) meta-analysis. New Dir Child Adolesc Dev 2021;2021:67–94.

3. Jeon H, Park H, Choi J. Theoretical background, clinical applications, and interdisciplinary research of the Strange Situation Procedure. J Korean Neuropsychiatr Assoc 2026;65:143–158.

4. Mesman J, Minter T, Angnged A, Cissé IAH, Salali GD, Migliano AB. Universality without uniformity: a culturally inclusive approach to sensitive responsiveness in infant caregiving. Child Dev 2018;89:837–850.

5. Jin MK, Jacobvitz D, Hazen N, Jung SH. Maternal sensitivity and infant attachment security in Korea: cross-cultural validation of the Strange Situation. Attach Hum Dev 2012;14:33–44.

6. Super CM, Harkness S. The developmental niche: a conceptualization at the interface of child and culture. Int J Behav Dev 1986;9:545–569.

7. Chaudhary N, Salali GD, Swanepoel A. Sensitive responsiveness and multiple caregiving networks among Mbendjele BaYaka hunter-gatherers: potential implications for psychological development and well-being. Dev Psychol 2024;60:422–440.

8. Kwon J, Park H. Methodological review of eHRAF utilization in biological anthropology research: an introduction to text corpus-based comparative studies using eHRAF World Cultures and eHRAF Archaeology. Anat Biol Anthropol 2026;39:15–29.

9. Human Relations Area Files. History and development of the HRAF collections [Internet]. Available at: https://hraf.yale.edu/about/history-and-development/. Accessed November 18, 2026.

10. Murdock GP, White DR. Standard cross-cultural sample. Ethnology 1969;8:329–369.

11. Barry H III, Paxson LM. Infancy and early childhood: cross-cultural codes 2. Ethnology 1971;10:466–508.

12. Human Relations Area Files. Probability Sample Files [Internet]. Available at: https://hraf.yale.edu/resources/reference/probability-sample-files-psf/. Accessed November 18, 2026.

13. Kirby KR, Gray RD, Greenhill SJ, Jordan FM, Gomes-Ng S, Bibiko HJ, et al. D-PLACE: a global database of cultural, linguistic and environmental diversity. PLoS One 2016;11:e0158391.

14. D-PLACE. What’s new? [Internet]. Available at: https://d-place.org/changes. Accessed November 18, 2026.

15. Ember CR. Using the HRAF collection of ethnography in conjunction with the Standard Cross-Cultural Sample and the Ethnographic Atlas. Cross Cult Res 2007;41:396–427.

16. Human Relations Area Files. SCCS cases in eHRAF World Cultures [Internet]. Available at: https://hraf.yale.edu/resources/reference/sccs-cases-in-ehraf/. Accessed November 18, 2026.

17. Divale W. Pre-coded variables for the Standard Cross-Cultural Sample from World Cultures. Volume I. Jamaica (NY): York College, City University of New York; 2000.

18. Benjamini Y, Hochberg Y. Controlling the false discovery rate: a practical and powerful approach to multiple testing. J R Stat Soc Series B Stat Methodol 1995;57:289–300.

19. Marlowe F. Paternal investment and the human mating system. Behav Processes 2000;51:45–61.

20. Broesch T, von Rueden C, Yurkowski K, Quinn H, Alami S, Davis HE, et al. Fatherhood and child– father attachment in two small-scale societies. J Cross Cult Psychol 2023;54:591–609.

21. Rosenbaum S, Kuzawa CW, McDade TW, Bechayda SA, Gettler LT. Neither environmental unpredictability nor harshness predict reliance on alloparental care among families in Cebu, Philippines. Dev Psychopathol 2022;34:743–754.

22. Qamar AH. Belief in the evil eye and early childcare in rural Punjab, Pakistan. Asian Ethnol 2016;75:397–418.

23. Quinlan RJ, Quinlan MB. Human lactation, pair-bonds, and alloparents: a cross-cultural analysis. Hum Nat 2008;19:87–102.

24. Robinson WS. Ecological correlations and the behavior of individuals. Am Sociol Rev 1950;15:351–357.

25. Lima-Ribeiro MS, Varela S, González-Hernández J, de Oliveira G, Diniz-Filho JAF, Terribile LC. EcoClimate: a database of climate data from multiple models for past, present, and future for macroecologists and biogeographers. Biodivers Inform 2015;10:1–21. 10.17161/bi.v10i0.4955

