## Supplementary Tables S1-S5 for "Nonparental Shared Care and Attachment in the Standard Cross-Cultural Sample"

##### Hypotheses and variables

Tables S1–S4 present the 30 exploratory hypotheses in four domains. Each entry gives the prediction, psychiatric and anthropological rationale, design limitations, result, and a proposed follow-up. Beneath each entry, the numbers refer to Standard Cross-Cultural Sample (SCCS) variables. Their roles are given in model order, followed by any category recoding. Regression models also include Glottolog macroarea fixed effects. Table S5 lists the corresponding codebook titles.

##### Estimates and decision criteria

Each sample size counts societies. Confidence intervals are individual 95% intervals. The Benjamini–Hochberg correction was applied to the full family of 30 hypotheses. “Predicted” and “opposite” refer to the sign of the estimate relative to the specified prediction. “Nominal only” indicates $p < 0.05$ with $q \geq 0.05$. An estimate with $p \geq 0.05$ remains inconclusive. Both categories of a binary variable required at least 10 societies. For paired mean differences, at least 10 societies had to have a nonzero difference. The hypotheses, rationales, and follow-up designs were not publicly preregistered.

##### Follow-up priorities

The discussion identifies three priorities for follow-up. H24 concerns public affection and comfort during distress. H13 concerns older children’s caregiving roles around weaning. H07 and H12 concern continuity in the provision of comfort as caregivers change.

Figures 2–5 in the article present the estimates for the four domains.

#### Supplementary Table S1. Ecological conditions and caregiving

| Hypothesis and prediction | Rationale | Design appraisal | Result [95% CI] | Proposed follow-up |
| --- | --- | --- | --- | --- |
| H01 Shortage × nonmaternal care<br>Nonmaternal care buffers the association between chronic resource shortage and lower crying responsiveness. | Psychiatric<br>A second available caregiver may preserve access to comfort.<br>Anthropological<br>Resource scarcity may constrain several helpers at once. | Strength<br>Tests moderation instead of equating sharing with benefit.<br>Limitation<br>Nonmaternal care includes fathers and does not measure hours of relief. | $n = 76$<br>Interaction ($b×$)<br>−0.149 [−0.438, 0.140]<br>$p = 0.308$, $q = 0.712$<br>Inconclusive | Observations of caregiver availability and responses during lean and ordinary seasons. |
| **Outcome** 31 **Predictor** 1685 **Moderator** 51 | | | | |
| H02 Acute threats vs. chronic shortage<br>The slope for crying responsiveness is more positive for weather or pest threats than for chronic resource shortage. | Psychiatric<br>An acute threat may mobilize protection while prolonged scarcity depletes caregiver capacity.<br>Anthropological<br>Episodic shocks and recurrent shortages impose different labor demands. | Strength<br>Directly contrasts the two associations within the same societies.<br>Limitation<br>Ratings capture hazards on different timescales and cannot date the infant’s exposure. | $n = 56$<br>Contrast of standardized associations ($Δb$)<br>0.445 [−0.139, 1.030]<br>$p = 0.132$, $q = 0.441$<br>Inconclusive | Seasonal food histories linked to dated accounts of caregiver responses. |
| **Outcome** 31 **Predictor contrast** 1684 minus 1685 | | | | |

SCCS, Standard Cross-Cultural Sample (variable titles in Table S5). CI, individual 95% confidence interval. q, Benjamini–Hochberg adjusted $p$ across 30 hypotheses. Nominal only: $p < 0.05$ and $q ≥ 0.05$. Inconclusive: $p ≥ 0.05$. Predicted and opposite denote the sign relative to the prediction.

### Supplementary Table S1. Ecological conditions and caregiving (cont)

| Hypothesis and prediction | Rationale | Design appraisal | Result [95% CI] | Proposed follow-up |
| --- | --- | --- | --- | --- |
| H03 Women’s production × nonmaternal care<br>Greater nonmaternal care predicts a less positive slope for the association between women’s subsistence contribution and caregiver hostility. | Psychiatric<br>Substitute care may relieve competing demands during adult work.<br>Anthropological<br>Women’s contribution to production and access to helpers can vary independently. | Strength<br>Distinguishes labor demands from a potential source of relief.<br>Limitation<br>Production share is not time pressure, and hostility is rated across caregivers. | $n = 87$<br>Interaction ($b_×$)<br>−0.019 [−0.289, 0.251]<br>$p = 0.887$, $q = 1.000$<br>Inconclusive | Caregiver time budgets linked to the identity of substitute caregivers and to observations of discipline. |
| **Outcome** 504 **Predictor** 826 **Moderator** 52 | | | | |
| H04 Settlement and bodily contact<br>Permanent settlement predicts lower bodily contact relative to crying responsiveness after adjustment for annual mean temperature. | Psychiatric<br>Physical closeness and responding to distress may diverge.<br>Anthropological<br>Travel and work arrangements influence how often infants must be carried. | Strength<br>Compares physical and responsive care within societies.<br>Limitation<br>Settlement codes conceal mobility within households and seasonal camps. | $n = 84$<br>Contrast of standardized associations ($\Delta b$)<br>−0.148 [−0.626, 0.329]<br>$p = 0.538$, $q = 0.897$<br>Inconclusive | Comparisons of transport, rest, and distress episodes in matched seasons. |
| **Outcome contrast** 26 minus 31 **Predictor** 61 **Covariate** AnnualMeanTemperature<br>**Category coding** Settlement (61): 6, permanent, versus 1–5, other settlement patterns. | | | | |

SCCS, Standard Cross-Cultural Sample (variable titles in Table S5). CI, individual 95% confidence interval. q, Benjamini–Hochberg adjusted p across 30 hypotheses. Nominal only: $p < 0.05$ and $q \geq 0.05$. Inconclusive: $p \geq 0.05$. Predicted and opposite denote the sign relative to the prediction.

### Supplementary Table S1. Ecological conditions and caregiving (cont)

| Hypothesis and prediction | Rationale | Design appraisal | Result [95% CI] | Proposed follow-up |
| --- | --- | --- | --- | --- |
| H05 Shortage × food storage<br>Food storage attenuates the association of chronic shortage with low responsiveness. | Psychiatric<br>Reliable food access might reduce interruptions in soothing.<br>Anthropological<br>Storage technology may buffer seasonal scarcity, depending on who controls stores. | Strength<br>Poses a directional buffering hypothesis with observable material practices.<br>Limitation<br>Severe shortage was absent among the 16 societies at the highest storage level. | $n = 78$<br>Interaction ($b_\times$)<br>−0.295 [−0.549, −0.040]<br>$p = 0.024$, $q = 0.119$<br>Nominal only, opposite | Comparisons of households with similar shortages but different access to stored food. |
| **Outcome** 31 **Predictor** 1685 **Moderator** 21 | | | | |
| H06 Residence × nonmaternal care<br>The association between nonmaternal care and crying responsiveness is more positive in matrilocal societies than in patrilocal societies. | Psychiatric<br>A familiar helper might recognize an infant’s signals sooner.<br>Anthropological<br>Postmarital residence can affect access to a mother’s relatives. | Strength<br>Separates residence norms from reported care participation.<br>Limitation<br>Residence prescriptions do not identify actual kin, distance or relationship quality. | $n = 84$<br>Interaction ($b\times$)<br>−0.192 [−0.700, 0.317]<br>$p = 0.455$, $q = 0.802$<br>Inconclusive | Household rosters linked to the identity of the responder across repeated episodes. |
| **Outcome** 31 **Predictor** 51 **Moderator** 69<br>**Category coding** Residence (69): 1, matrilocal, versus 3, patrilocal. Codes 2, 4, and 5 were excluded. | | | | |

SCCS, Standard Cross-Cultural Sample (variable titles in Table S5). CI, individual 95% confidence interval. q, Benjamini–Hochberg adjusted p across 30 hypotheses. Nominal only: $p < 0.05$ and $q \geq 0.05$. Inconclusive: $p \geq 0.05$. Predicted and opposite denote the sign relative to the prediction.

### Supplementary Table S1. Ecological conditions and caregiving (cont)

| Hypothesis and prediction | Rationale | Design appraisal | Result [95% CI] | Proposed follow-up |
| --- | --- | --- | --- | --- |
| H07 Men’s absence × nonparental care<br>Nonparental care buffers the association of married men’s absence with caretaker indifference. Nonparental care is rated for boys in the first half of childhood. | Psychiatric<br>Continuity of substitute care matters when a parent is unavailable.<br>Anthropological<br>Men’s seasonal or work-related absences need not entail a child losing a caregiver. | Strength<br>Closest explicit test of a substitution mechanism in this set.<br>Limitation<br>A societal absence score cannot identify a particular child with an absent parent. | $n = 49$<br>Interaction ($b×$)<br>−0.070 [−0.949, 0.809]<br>$p = 0.873$, $q = 1.000$<br>Inconclusive | Episode histories documenting the reason for and duration of absence, the substitute caregiver’s identity, and repeated responses to distress. |
| **Outcome** 516 **Predictor** 715 **Moderator** 361<br>**Category coding** Married men’s absence (715): 3, currently common, versus 1, no systematic absence. Code 2, absence within living memory, was excluded. | | | | |
| H09 External warfare and caregiver control<br>External warfare is more strongly associated with caregiver control than with caregiver hostility after adjustment for internal warfare. | Psychiatric<br>Protective restriction and interpersonal aggression differ clinically.<br>Anthropological<br>Conflict may change supervision, mobility and exposure to outsiders. | Strength<br>Compares two possible responses to the same external condition.<br>Limitation<br>Timing of war and ethnographic ratings may not overlap. | $n = 77$<br>Contrast of standardized associations ($Δb$)<br>−0.041 [−0.410, 0.327]<br>$p = 0.824$, $q = 1.000$<br>Inconclusive | Dated conflict histories linked to the stated purpose of restrictions on children’s behavior (safety, obedience, or punishment). |
| **Outcome contrast** 528 minus 504 **Predictor** 1650 **Covariate** 1649 | | | | |

SCCS, Standard Cross-Cultural Sample (variable titles in Table S5). CI, individual 95% confidence interval. q, Benjamini–Hochberg adjusted p across 30 hypotheses. Nominal only: $p < 0.05$ and $q ≥ 0.05$. Inconclusive: $p ≥ 0.05$. Predicted and opposite denote the sign relative to the prediction.

### Supplementary Table S1. Ecological conditions and caregiving (cont)

| Hypothesis and prediction | Rationale | Design appraisal | Result [95% CI] | Proposed follow-up |
| --- | --- | --- | --- | --- |
| H26 Shortage and caretaker indifference<br>Chronic shortage is more strongly associated with caretaker indifference than with caregiver hostility. | Psychiatric<br>Care omissions and hostile acts represent different exposures.<br>Anthropological<br>Resource access may constrain provisioning and supervision differently. | Strength<br>Tests specificity through a direct coefficient contrast.<br>Limitation<br>A shortage rating does not separate inability to provide from intentional neglect. | $n = 70$<br>Contrast of standardized associations ($\Delta b$)<br>0.002 [−0.284, 0.287]<br>$p = 0.992$, $q = 1.000$<br>Inconclusive | Dated accounts distinguishing unavailable material resources, alternative care, and explicit refusal of care. |
| **Outcome contrast** 516 minus 504 **Predictor** 1685 | | | | |
| H27 External warfare and hostility<br>External warfare is more strongly associated with caregiver hostility than with caretaker indifference after adjustment for internal warfare. | Psychiatric<br>Threat may alter aggressive interactions and caregiver availability through different processes.<br>Anthropological<br>Displacement separates families and may disrupt ordinary observation. | Strength<br>Compares hostility and neglect within the same set of societies.<br>Limitation<br>Community exposure does not identify which households experienced violence or displacement. | $n = 67$<br>Contrast of standardized associations ($\Delta b$)<br>0.012 [−0.407, 0.430]<br>$p = 0.956$, $q = 1.000$<br>Inconclusive | Family-level comparisons before and after documented displacement. |
| **Outcome contrast** 504 minus 516 **Predictor** 1650 **Covariate** 1649 | | | | |

SCCS, Standard Cross-Cultural Sample (variable titles in Table S5). CI, individual 95% confidence interval. q, Benjamini–Hochberg adjusted p across 30 hypotheses. Nominal only: $p < 0.05$ and $q \geq 0.05$. Inconclusive: $p \geq 0.05$. Predicted and opposite denote the sign relative to the prediction.

### Supplementary Table S1. Ecological conditions and caregiving (cont)

| Hypothesis and prediction | Rationale | Design appraisal | Result [95% CI] | Proposed follow-up |
|---|---|---|---|---|
| H28 Pathogen burden and disease protection<br>Pathogen burden is more strongly associated with protection against childhood illness than with crying responsiveness after adjustment for annual mean temperature. | Psychiatric<br>Protection against illness and responding to affective distress have different immediate goals.<br>Anthropological<br>Disease avoidance practices may be embedded in domestic technologies and beliefs. | Strength<br>Tests a specific behavioral prediction with a climate covariate.<br>Limitation<br>Historical pathogen burden may not match the time or local meaning of protection practices. | $n = 100$<br>Contrast of standardized associations ($\Delta b$)<br>−0.055 [−0.657, 0.547]<br>$p = 0.857$, $q = 1.000$<br>Inconclusive | Local disease histories linked to documented preventive practices and responses to distress. |
| **Outcome contrast** 37 minus 31 **Predictor** 1260 **Covariate** AnnualMeanTemperature | | | | |

SCCS, Standard Cross-Cultural Sample (variable titles in Table S5). CI, individual 95% confidence interval. q, Benjamini–Hochberg adjusted p across 30 hypotheses. Nominal only: $p < 0.05$ and $q \geq 0.05$. Inconclusive: $p \geq 0.05$. Predicted and opposite denote the sign relative to the prediction.

### Supplementary Table S2. Caregiver roles and developmental transitions

| Hypothesis and prediction | Rationale | Design appraisal | Result [95% CI] | Proposed follow-up |
| --- | --- | --- | --- | --- |
| H08 Nonmaternal care and weaning<br>Greater nonmaternal care predicts a lower probability of forceful weaning after adjustment for age at the end of weaning. | Psychiatric<br>A familiar substitute might ease distress during feeding transitions.<br>Anthropological<br>Feeding and soothing can pass to different household members. | Strength<br>Separates the manner of weaning from its timing.<br>Limitation<br>The weaning category compresses different practices and cannot establish who comforted the child. | $n = 137$<br>Probability change per predictor unit ($\Delta P$)<br>−0.004 [−0.080, 0.072]<br>$p = 0.918$, $q = 1.000$<br>Inconclusive | Records of when feeding ceased and who comforted the child in the weeks around weaning. |
| **Outcome** 39 **Predictor** 51 **Covariate** 45<br>**Category coding** Weaning (39): 2, 4, and 6, severe (forceful), versus 1, 3, 5, and 7, gentle. | | | | |
| H10 Child vs. adult family caregivers<br>Crying responsiveness is lower where the principal infant caregivers or companions are children than where they are adult family members, after adjustment for nonmaternal care. | Psychiatric<br>Access to an adult when distressed may depend on a young helper’s supervision.<br>Anthropological<br>Sibling companionship and delegated childcare can be coded together. | Strength<br>Contrasts caregiver composition at comparable levels of nonmaternal involvement.<br>Limitation<br>A companion may be playing while a nearby adult remains responsible. | $n = 81$<br>Adjusted group difference ($\Delta z$)<br>0.054 [−0.464, 0.572]<br>$p = 0.836$, $q = 1.000$<br>Inconclusive | Observations of who supervised the helper and who responded when the infant signaled distress. |
| **Outcome** 31 **Predictor** 55 **Covariate** 51<br>**Category coding** Caregivers or companions (55): 1–3, children, versus 4 and 6, adult family. Codes 7 and 9, others, were excluded. | | | | |

SCCS, Standard Cross-Cultural Sample (variable titles in Table S5). CI, individual 95% confidence interval. q, Benjamini–Hochberg adjusted p across 30 hypotheses. Nominal only: $p < 0.05$ and $q \geq 0.05$. Inconclusive: $p \geq 0.05$. Predicted and opposite denote the sign relative to the prediction.

### Supplementary Table S2. Caregiver roles and developmental transitions (cont)

| Hypothesis and prediction | Rationale | Design appraisal | Result [95% CI] | Proposed follow-up |
|---|---|---|---|---|
| H11 Paternal proximity and responsiveness<br>Paternal proximity predicts greater crying responsiveness after adjustment for nonmaternal care. | Psychiatric<br>An available father may be able to respond to distress.<br>Anthropological<br>Fathers may carry, play or work near an infant without routinely soothing it. | Strength<br>Separates father-specific proximity from overall nonmaternal involvement.<br>Limitation<br>The crying code does not identify the responder. | $n = 94$<br>Rank-standardized slope (b)<br>0.220 [0.001, 0.438]<br>$p = 0.049$, $q = 0.211$<br>Nominal only, predicted | Identification of the first responder in comparable episodes with and without the father present. |
| **Outcome** 31 **Predictor** 53 **Covariate** 51 | | | | |
| H12 Paternal proximity by age<br>Paternal proximity is higher in early childhood than in infancy. | Psychiatric<br>The availability of a particular caregiver may change with development.<br>Anthropological<br>Changes in mobility, play and work may reorganize father–child contact. | Strength<br>Paired comparison uses the same five-point scale in each society.<br>Limitation<br>Stages describe typical children, not a longitudinal dyad or a measure of security. | $n = 139$<br>Paired score difference ($\Delta$score)<br>0.367 [0.263, 0.471]<br>$p < 0.001$, $q < 0.001$<br>$q < 0.05$, predicted (descriptive comparison) | Coding of activities and initiators during contact, followed by observation of the same father–child dyads across stages. |
| **Paired outcome** 54 − 53 (early childhood minus infancy) | | | | |

SCCS, Standard Cross-Cultural Sample (variable titles in Table S5). CI, individual 95% confidence interval. q, Benjamini–Hochberg adjusted p across 30 hypotheses. Nominal only: $p < 0.05$ and $q \geq 0.05$. Inconclusive: $p \geq 0.05$. Predicted and opposite denote the sign relative to the prediction. Paired mean differences required at least 10 nonzero differences.

### Supplementary Table S2. Caregiver roles and developmental transitions (cont)

| Hypothesis and prediction | Rationale | Design appraisal | Result [95% CI] | Proposed follow-up |
| --- | --- | --- | --- | --- |
| H13 Older children and age at weaning<br>Weaning ends earlier in societies where older children serve as principal caregivers or companions than in societies where adults do, after adjustment for nonmaternal care. | Psychiatric<br>The transition may change access to a familiar source of comfort.<br>Anthropological<br>Ending breastfeeding may allow older children to accompany the child, or their care may permit earlier weaning. | Strength<br>Links a transition in feeding with a change in social partners.<br>Limitation<br>Companionship and responsibility are combined. Nominal significance did not persist after Eurasia was excluded. | $n = 67$<br>Adjusted group difference ($\Delta z$)<br>−0.731 [−1.242, −0.220]<br>$p = 0.006$, $q = 0.087$<br>Nominal only, predicted | Event histories of feeding changes, adult supervision, and transfers of responsibility for comforting the child. |
| **Outcome** 45 **Predictor** 56 **Covariate** 52<br>**Category coding** Caregivers or companions (56): 4–6, older children, versus 7–9, adults. Codes 1–3, peers, were excluded. | | | | |
| H14 Nonparental discipline and hostility<br>Greater nonparental involvement in discipline predicts greater caregiver hostility after adjustment for nonparental care and authority. All three nonparental roles are rated for boys in the first half of childhood. | Psychiatric<br>Several adults may provide consistent guidance or conflicting sanctions.<br>Anthropological<br>Authority to discipline may be distributed differently from everyday care. | Strength<br>Separates actual disciplinary involvement from formal authority.<br>Limitation<br>Society-wide hostility cannot identify the individual imposing a sanction. | $n = 50$<br>Rank-standardized slope ($b$)<br>0.241 [−0.127, 0.609]<br>$p = 0.194$, $q = 0.529$<br>Inconclusive | Accounts linking each disciplinary episode to the relationship, reason, action taken, and any subsequent repair. |
| **Outcome** 504 **Predictor** 393 **Covariates** 361, 377 | | | | |

SCCS, Standard Cross-Cultural Sample (variable titles in Table S5). CI, individual 95% confidence interval. $q$, Benjamini–Hochberg adjusted $p$ across 30 hypotheses. Nominal only: $p < 0.05$ and $q \geq 0.05$. Inconclusive: $p \geq 0.05$. Predicted and opposite denote the sign relative to the prediction.

### Supplementary Table S2. Caregiver roles and developmental transitions (cont)

| Hypothesis and prediction | Rationale | Design appraisal | Result [95% CI] | Proposed follow-up |
|---|---|---|---|---|
| H15 Care and parental warmth<br>Greater female responsibility for parental care of boys in the first half of childhood predicts higher maternal warmth relative to paternal warmth. | Psychiatric<br>More contact may provide more opportunities to observe warmth.<br>Anthropological<br>Work and residence patterns affect the visibility of maternal and paternal care. | Strength<br>Compares parent-specific ratings on a common scale.<br>Limitation<br>Exposure time and observer access may affect both ratings. | $n = 48$<br>Slope for standardized parental warmth contrast ($b[M-P]$)<br>0.091 [−0.238, 0.419]<br>$p = 0.581$, $q = 0.917$<br>Inconclusive | Observations of each parent with the same child, accounting for opportunities to interact. |
| **Outcome contrast** 483 minus 486 **Predictor** 369 | | | | |

SCCS, Standard Cross-Cultural Sample (variable titles in Table S5). CI, individual 95% confidence interval. q, Benjamini–Hochberg adjusted p across 30 hypotheses. Nominal only: $p < 0.05$ and $q \geq 0.05$. Inconclusive: $p \geq 0.05$. Predicted and opposite denote the sign relative to the prediction.

### Supplementary Table S3. Physical access and responsiveness

| Hypothesis and prediction | Rationale | Design appraisal | Result [95% CI] | Proposed follow-up |
| --- | --- | --- | --- | --- |
| H16 Bed sharing and responsiveness<br>Mother–infant bed sharing predicts higher crying responsiveness beyond bodily contact. | Psychiatric<br>Nighttime proximity can shorten the time to detect distress.<br>Anthropological<br>Sleeping surfaces and sleeping partners reflect household routines. | Strength<br>Separates sleeping arrangement from general bodily contact.<br>Limitation<br>Bed sharing does not describe whether the adult is awake or notices a signal. | $n = 70$<br>Adjusted group difference ($\Delta z$)<br>0.269 [−0.366, 0.905]<br>$p = 0.401$, $q = 0.751$<br>Inconclusive | Repeated observations of night waking, caregiver proximity, and response latency. |
| **Outcome** 31 **Predictor** 23 **Covariate** 26<br>**Category coding** Sleeping proximity (23): 6–9, mother and infant in the same bed, versus 2 and 4, mother in the same room but coded as not sharing the bed. Code 5, beds unspecified, was excluded. | | | | |
| H17 Facing the carrier and responsiveness<br>Facing the carrier predicts higher crying responsiveness at a similar level of bodily contact. | Psychiatric<br>Face visibility might change opportunities to detect cues.<br>Anthropological<br>Orientation depends on carrying devices and the carrier’s activity. | Strength<br>Holds overall contact constant while testing an aspect of orientation.<br>Limitation<br>Facing the carrier need not imply eye contact, especially during sleep. | $n = 76$<br>Adjusted group difference ($\Delta z$)<br>−0.160 [−0.983, 0.663]<br>$p = 0.700$, $q = 1.000$<br>Inconclusive | Episode-level coding of head orientation, visibility, arousal, and the response to an observed signal. |
| **Outcome** 31 **Predictor** 30 **Covariate** 26<br>**Category coding** Orientation (30): 2, toward the carrier, versus 1, away from the carrier. | | | | |

SCCS, Standard Cross-Cultural Sample (variable titles in Table S5). CI, individual 95% confidence interval. q, Benjamini–Hochberg adjusted $p$ across 30 hypotheses. Nominal only: $p < 0.05$ and $q \geq 0.05$. Inconclusive: $p \geq 0.05$. Predicted and opposite denote the sign relative to the prediction.

### Supplementary Table S3. Physical access and responsiveness (cont)

| Hypothesis and prediction | Rationale | Design appraisal | Result [95% CI] | Proposed follow-up |
| --- | --- | --- | --- | --- |
| H18 Slings vs. cradleboards<br>Sling or pouch use predicts higher later contact than rigid cradleboard use, given early contact. | Psychiatric<br>A device can support bodily proximity while constraining mobility.<br>Anthropological<br>Transport technologies differ with terrain, labor and infant age. | Strength<br>Explicitly compares two device classes at similar initial contact.<br>Limitation<br>Multiple devices can be used in one setting or at different times of day. | $n = 76$<br>Adjusted group difference ($\Delta z$)<br>0.189 [−0.223, 0.602]<br>$p = 0.363$, $q = 0.726$<br>Inconclusive | Observations across activities and seasons documenting carrying device, duration, and contact with skin or clothing. |
| **Outcome** 27 **Predictor** 28 **Covariate** 26<br>**Category coding** Carrying device (28): 3, sling or pouch, versus 5, rigid cradleboard. Codes 1, 2, and 4 were excluded. | | | | |
| H19 Restraint vs. contact<br>High restraint declines more than high contact between early and later infancy. | Psychiatric<br>Reduced restriction and reduced bodily closeness need not have the same implications for exploration.<br>Anthropological<br>An infant can remain carried while gaining freedom of movement. | Strength<br>Contrasts two changes within the same societies.<br>Limitation<br>Codes 4–5 define high restraint or contact. Dichotomizing loses variation and the stages describe different infants. | $n = 92$<br>Proportion-change contrast ($\Delta\Delta P$)<br>0.065 [−0.041, 0.171]<br>$p = 0.225$, $q = 0.563$<br>Inconclusive | Separate measures of movement and contact within episodes, by age and device type. |
| **Paired outcome** (24 − 25) − (26 − 27), after dichotomizing each rating<br>**Category coding** Each restraint or contact rating (24–27): codes 4 and 5 indicate high levels. The contrast compares the two declines from early to later infancy. | | | | |

SCCS, Standard Cross-Cultural Sample (variable titles in Table S5). CI, individual 95% confidence interval. q, Benjamini–Hochberg adjusted $p$ across 30 hypotheses. Nominal only: $p < 0.05$ and $q \geq 0.05$. Inconclusive: $p \geq 0.05$. Predicted and opposite denote the sign relative to the prediction. Paired mean differences required at least 10 nonzero differences.

### Supplementary Table S3. Physical access and responsiveness (cont)

| Hypothesis and prediction | Rationale | Design appraisal | Result [95% CI] | Proposed follow-up |
| --- | --- | --- | --- | --- |
| H20 Early contact and self-reliance<br>Higher early contact predicts greater emphasis on self-reliance after accounting for later contact. The outcome applies to boys in the first half of childhood. | Psychiatric<br>Early access to care may coexist with later encouragement of exploration.<br>Anthropological<br>Independence training reflects local expectations about competence. | Strength<br>Separates early and later contact in the same model.<br>Limitation<br>A socialization goal does not measure a child’s use of a secure base. | $n = 106$<br>Rank-standardized slope (b)<br>0.239 [−0.248, 0.725]<br>$p = 0.333$, $q = 0.713$<br>Inconclusive | Observations of caregiver encouragement and child-initiated exploration in the same dyads. |
| **Outcome** 306 **Predictor** 26 **Covariate** 27 | | | | |
| H21 Active motor facilitation and responsiveness<br>Active facilitation of motor development predicts higher crying responsiveness. | Psychiatric<br>Guiding movement and responding to distress could reflect distinct forms of attention.<br>Anthropological<br>Motor practice may follow local expectations about posture and skill acquisition. | Strength<br>Examines whether two observable caregiving practices co-occur.<br>Limitation<br>Training prescribed by custom need not reflect sensitivity to individual signals. | $n = 60$<br>Rank-standardized slope (b)<br>0.194 [−0.099, 0.487]<br>$p = 0.191$, $q = 0.529$<br>Inconclusive | Coding of who initiated the activity (infant or adult), cues to stop, and subsequent responses. |
| **Outcome** 31 **Predictor** 40 | | | | |

SCCS, Standard Cross-Cultural Sample (variable titles in Table S5). CI, individual 95% confidence interval. q, Benjamini–Hochberg adjusted p across 30 hypotheses. Nominal only: $p < 0.05$ and $q \geq 0.05$. Inconclusive: $p \geq 0.05$. Predicted and opposite denote the sign relative to the prediction.

### Supplementary Table S3. Physical access and responsiveness (cont)

| Hypothesis and prediction | Rationale | Design appraisal | Result [95% CI] | Proposed follow-up |
| --- | --- | --- | --- | --- |
| H22 Responsiveness and frequent crying<br>Greater crying responsiveness predicts a lower probability of frequent crying. | Psychiatric<br>Soothing may reduce distress, while frequent distress can also elicit more care.<br>Anthropological<br>Norms influence when crying is noticed and considered reportable. | Strength<br>Pairs a caregiving response with a reported child behavior.<br>Limitation<br>Reverse direction and observer thresholds remain plausible. | $n = 43$<br>Probability change per predictor unit ($\Delta P$)<br>−0.122 [−0.265, 0.021]<br>$p = 0.092$, $q = 0.345$<br>Inconclusive | Repeated observations of cry onset and response time within caregiver–infant pairs. |
| **Outcome** 32 **Predictor** 31<br>**Category coding** Crying (32): 4 and 5, frequent, versus 1–3, less frequent. | | | | |
| H23 Contact and prolonged crying<br>More early contact predicts less prolonged crying after accounting for responsiveness. | Psychiatric<br>Contact may facilitate regulation even before an overt response.<br>Anthropological<br>Carrying practices can alter opportunities to hear and record crying. | Strength<br>Separates crying duration from responsiveness and bodily contact.<br>Limitation<br>Only 8 of 40 candidate societies had prolonged crying. The binary outcome required at least 10 societies per category. | 40 candidate societies<br>Estimate, CI, p, and q unavailable<br>Estimation deferred | Continuous measures of cry duration in contrasting cases with documented observation periods. |
| **Outcome** 32 **Predictor** 26 **Covariate** 31<br>**Category coding** Crying (32): 3 and 5, prolonged, versus 1, 2, and 4, shorter episodes. | | | | |

SCCS, Standard Cross-Cultural Sample (variable titles in Table S5). CI, individual 95% confidence interval. q, Benjamini–Hochberg adjusted p across 30 hypotheses. Nominal only: $p < 0.05$ and $q \geq 0.05$. Inconclusive: $p \geq 0.05$. Predicted and opposite denote the sign relative to the prediction. Estimation deferred: no estimate or individual p or q is reported. For the 30-test correction only, p was set to 1.

### Supplementary Table S4. Affection, socialization, and discipline

| Hypothesis and prediction | Rationale | Design appraisal | Result [95% CI] | Proposed follow-up |
| --- | --- | --- | --- | --- |
| H24 Valuation and affection<br>Societal valuation of boys is more strongly associated with expressed affection for boys than with reverse-scored caretaker indifference. The first two ratings refer to boys in the first half of childhood. Indifference uses the published sex-combined rating. | Psychiatric<br>Visible affection and meeting a child’s needs can diverge.<br>Anthropological<br>Local rules govern the public display of affection or praise. | Strength<br>Directly compares two associations with the same predictor.<br>Limitation<br>Age and sex coverage differ across codes, and expression items may share observer bias. | $n = 84$<br>Contrast of standardized associations ($\Delta b$)<br>0.285 [0.041, 0.529]<br>$p = 0.023$, $q = 0.119$<br>Nominal only, predicted | Comparisons of public affection and private comfort in the same source, matched by child age and sex. |
| **Outcome contrast** 469 minus reverse-scored 516 **Predictor** 473 | | | | |
| H25 Control and socialization<br>Caregiver control is more strongly associated with obedience training than with self-reliance training after adjustment for hostility. Both outcomes refer to boys in the first half of childhood. | Psychiatric<br>Behavioral limits can serve different developmental goals.<br>Anthropological<br>Local concepts of competent conduct may emphasize compliance or initiative. | Strength<br>Distinguishes control from hostility and contrasts two socialization goals.<br>Limitation<br>Nominal significance did not persist with language-family clustering ($p = 0.063$) or the family-level wild bootstrap ($p = 0.157$). | $n = 81$<br>Contrast of standardized associations ($\Delta b$)<br>0.460 [0.104, 0.816]<br>$p = 0.012$, $q = 0.090$<br>Nominal only, predicted | Comparisons across language groups of the stated aim, setting, and response to each directive. |
| **Outcome contrast** 322 minus 306 **Predictor** 528 **Covariate** 504 | | | | |

SCCS, Standard Cross-Cultural Sample (variable titles in Table S5). CI, individual 95% confidence interval. q, Benjamini–Hochberg adjusted p across 30 hypotheses. Nominal only: $p < 0.05$ and $q \geq 0.05$. Inconclusive: $p \geq 0.05$. Predicted and opposite denote the sign relative to the prediction.

### Supplementary Table S4. Affection, socialization, and discipline (cont)

| Hypothesis and prediction | Rationale | Design appraisal | Result [95% CI] | Proposed follow-up |
|---|---|---|---|---|
| H29 Forceful weaning and punishment<br>Forceful weaning predicts higher corporal punishment ratings for boys in the first half of childhood after adjustment for age at the end of weaning. | Psychiatric<br>Coercion could recur across developmental transitions.<br>Anthropological<br>Feeding and discipline may be governed by different people and norms. | Strength<br>Separates weaning method from timing and specifies the sex and age of the outcome.<br>Limitation<br>The model cannot establish specificity to boys. Nominal significance did not persist when Africa or Papunesia was excluded. | $n = 127$<br>Adjusted group difference ($\Delta z$)<br>0.550 [0.129, 0.970]<br>$p = 0.011$, $q = 0.090$<br>Nominal only, predicted | Age-matched observations identifying who administered discipline and whether practices persisted within families. |
| **Outcome** 453 **Predictor** 39 **Covariate** 45<br>**Category coding** Weaning (39): 2, 4, and 6, severe (forceful), versus 1, 3, 5, and 7, gentle. | | | | |
| H30 Sex differences in punishment and affection<br>Is the sex receiving more punishment shown less affection, or do both concentrate in the same sex? | Psychiatric<br>Differential exposure requires separating attention from punishment.<br>Anthropological<br>Gendered socialization can alter who is observed and in which activities. | Strength<br>Compares boys’ and girls’ ratings within the same society.<br>Limitation<br>Of 123 candidate societies, 7 showed sex differences in punishment and 14 in affection. Punishment fell below the minimum of 10 informative societies. | 123 candidate societies<br>Estimate, CI, p, and q unavailable<br>Estimation deferred | Observations of comparable activities among boys and girls in settings with variation in sex differences in caregiving. |
| **Planned contrasts** Punishment (453, 454) and affection (469, 470), comparing boys and girls within each society | | | | |

SCCS, Standard Cross-Cultural Sample (variable titles in Table S5). CI, individual 95% confidence interval. q, Benjamini–Hochberg adjusted p across 30 hypotheses. Nominal only: $p < 0.05$ and $q \geq 0.05$. Inconclusive: $p \geq 0.05$. Predicted and opposite denote the sign relative to the prediction. Estimation deferred: no estimate or individual p or q is reported. For the 30-test correction only, p was set to 1.

### Supplementary Table S5. SCCS codebook titles and analytical labels

| SCCS identifier | Analytical label | Original English codebook title |
| --- | --- | --- |
| SCCS21 | Stored food surplus | Food Surplus via Storage |
| SCCS23 | Sleeping proximity of parents and infant | Sleeping Proximity of Parents to Infant |
| SCCS24 | Bodily restraint in early infancy | Bodily Restrictiveness - Early Infancy |
| SCCS25 | Bodily restraint in later infancy | Bodily Restrictiveness - Later Infancy |
| SCCS26 | Bodily contact in early infancy | Bodily Contact - Early Infancy |
| SCCS27 | Bodily contact in later infancy | Bodily Contact - Late Infancy |
| SCCS28 | Infant carrying device | Infant Carrying Devices |
| SCCS30 | Opportunity to face the carrier | Infant Eye Contact with Carrier |
| SCCS31 | Responsiveness to infant crying | Infant Crying - Response |
| SCCS32 | Frequency and duration of infant crying | Infant Crying - Amount |
| SCCS37 | Protection against childhood illness | Physical Protectiveness against Childhood Illness |
| SCCS39 | Age and severity of weaning | Weaning - Age and Severity |

Identifiers and codebook titles refer to the SCCS. In the caretaker series, “Overall” refers to caregivers collectively. “Aver” denotes the published rating for boys and girls combined. The analyses used the supplied combined rating.

### Supplementary Table S5. SCCS codebook titles and analytical labels (cont)

| SCCS identifier | Analytical label | Original English codebook title |
| --- | --- | --- |
| SCCS40 | Active facilitation of motor skills | Motor Skills - Encouragement in Childhood |
| SCCS45 | Age at the end of weaning | Weaning - Age of Termination |
| SCCS51 | Nonmaternal relationships in infancy | Non-maternal Relationships, Infancy |
| SCCS52 | Nonmaternal relationships in early childhood | Non-maternal Relationships, Early Childhood |
| SCCS53 | Paternal proximity in infancy | Role of Father, Infancy |
| SCCS54 | Paternal proximity in early childhood | Role of Father, Early Childhood |
| SCCS55 | Principal infant caregivers and companions | Principal Relationships, Infancy Caretakers and Companions |
| SCCS56 | Principal caregivers and companions in early childhood | Principal Relationships, Early Childhood Caretakers and Companions |
| SCCS61 | Permanence of settlement | Fixity of Settlement |
| SCCS69 | Postmarital residence | Marital Residence |
| SCCS306 | Training in self-reliance | Self-reliance: Early Boy |
| SCCS322 | Training in obedience | Obedience: Early Boy |

Identifiers and codebook titles refer to the SCCS. In the caretaker series, “Overall” refers to caregivers collectively. “Aver” denotes the published rating for boys and girls combined. The analyses used the supplied combined rating.

### Supplementary Table S5. SCCS codebook titles and analytical labels (cont)

| SCCS identifier | Analytical label | Original English codebook title |
| --- | --- | --- |
| SCCS361 | Nonparental involvement in care | Non-parental Involvement in Child Caring: Early Boy |
| SCCS369 | Sex of parental caregivers | Sex of Parental Caretakers: Early Boy |
| SCCS377 | Nonparental authority | Non-parental Involvement in Authority: Early Boy |
| SCCS393 | Nonparental involvement in discipline | Non-parental Involvement in Discipline: Early Boy |
| SCCS453 | Corporal punishment of boys | Corporal Punishment: Early Boys |
| SCCS454 | Corporal punishment of girls | Corporal Punishment: Early Girls |
| SCCS469 | Affection expressed toward boys | Affection: Early Boys |
| SCCS470 | Affection expressed toward girls | Affection: Early Girls |
| SCCS473 | Societal valuation of boys | Evaluation by Society: Early Boys |
| SCCS483 | Maternal warmth | Warmth and Affection of Caretakers - Mother: Aver |
| SCCS486 | Paternal warmth | Warmth and Affection of Caretakers - Father: Aver |
| SCCS504 | Caretaker hostility | Hostility and Aggression of Caretakers - Overall: Aver |

Identifiers and codebook titles refer to the SCCS. In the caretaker series, “Overall” refers to caregivers collectively. “Aver” denotes the published rating for boys and girls combined. The analyses used the supplied combined rating.

#### Supplementary Table S5. SCCS codebook titles and analytical labels (cont)

| SCCS identifier | Analytical label | Original English codebook title |
| --- | --- | --- |
| SCCS516 | Caretaker indifference (proxy for neglect) | Indifference of Caretakers - Overall: Aver |
| SCCS528 | Caregiver control | Control by Caretakers - Overall: Aver |
| SCCS715 | Systematic absence of married men | Systematic Absences of Married Males (Military Service, Labour Elsewhere, Extended Trade Expeditions, etc.) |
| SCCS826 | Women’s contribution to subsistence | Average Female Contribution to Subsistence |
| SCCS1260 | Total pathogen burden | Pathogen stress: Total Pathogen Stress |
| SCCS1649 | Frequency of internal warfare | Frequency of Internal Warfare (Resolved Rating) |
| SCCS1650 | Frequency of external warfare | Frequency of External Warfare (Resolved Rating) |
| SCCS1684 | Threat of weather or pest disasters | Threat of Weather or Pest Disasters |
| SCCS1685 | Chronic resource shortage | Chronic Resource Problems (Resolved Ratings) |

Identifiers and codebook titles refer to the SCCS. In the caretaker series, “Overall” refers to caregivers collectively. “Aver” denotes the published rating for boys and girls combined. The analyses used the supplied combined rating. Two additional ratings below document the preliminary warmth–hostility comparisons and are outside the 45 variables used in H01–H30. SCCS492 was also used in a sensitivity analysis for H03.

| SCCS identifier | Analytical label | Original English codebook title |
| --- | --- | --- |
| SCCS492 | Overall caregiver warmth and affection | Warmth and Affection of Caretakers - Overall: Aver |
| SCCS495 | Maternal hostility and aggression | Hostility and Aggression of Caretakers - Mother: Aver |

**Environmental covariate.** Annual mean temperature (AnnualMeanTemperature, °C) is the mean of monthly temperatures across the year, from the D-PLACE ecoClimate dataset (Lima-Ribeiro et al., 2015, Community Climate System Model historical baseline, 1900–1949). H04 and H28 adjust for this linked covariate, which has no SCCS identifier. **Missing-value codes.** Before ranking, 0 and 8 were set to missing for SCCS1684 and SCCS1685. For SCCS1649 and SCCS1650, 0 and 88 were set to missing, while 8 was retained as an ordinal rating. The SHA-256 checksum of the wide-format working file (SCCS_Dataset.csv) is 2293c2328ae1c108faa7b21145e70db2c3428bc635bf1b6e0b35ace07f72071f.
